# A Monte Carlo Framework for Cellular S-value Calculations in 2D In Vitro Radiopharmaceutical Dosimetry Across Therapeutic Radionuclides

**DOI:** 10.64898/2026.12.14.773788

**Authors:** Stefanos Margis, Giulia Tamborino, Konstantinos Chatzipapas, Irene van der Baan, Daan F. Boreel, Sandra Heskamp, J. Frank W. Nijsen, Mark W. Konijnenberg

## Abstract

**Background:** Accurate cellular dosimetry is essential for establishing reliable dose–effect relationships in preclinical targeted radionuclide therapy (TRT) studies. However, absorbed dose calculations depend strongly on the geometry of in vitro cell cultures, particularly for short-range particles whose ranges are comparable to cellular dimensions. This study systematically investigated the impact of cellular geometry, morphology, and radionuclide localization on S-values.

**Methods:** Cellular S-values were computed with Geant4 (v11.3.1) and MCNP6.2 for a representative 96-well plate geometry. A simplified monolayer model was compared with detailed three-dimensional cell population consisting of one thousand spherical cells and two adherent cell morphologies (ellipsoidal and truncated cone). Cellular and nuclear volumes were preserved across all geometries to isolate the effects of cell morphology. Simulations were performed for uniform medium irradiation and tumor cell targeted radionuclide distributions representing membrane-bound and cytoplasmic localization. Population-averaged S-values were calculated for whole-cell, cell nucleus, and membrane targets for radioisotopes ^177^Lu, ^161^Tb, ^90^Y, ^166^Ho, ^212^Pb and ^225^Ac.

**Results:** In the monolayer model, Geant4 and MCNP6.2 differeces ranged from -6.9% (^90^Y) to 10.7% (^225^Ac), with differences of 1.9%-5.0% for the remaining radionuclides. Under uniform medium irradiation, the monolayer model underestimated nucleus S-values relative to the individual cell model by 18% (MCNP6.2) and 22% (Geant4) for ^177^Lu. In targeted irradiation scenarios, cell morphology influenced absorbed-dose estimates; ellipsoidal and truncated-cone geometries yielded lower S-values than spheres for cytoplasmic sources (up to 32%), with more pronounced differences for membrane-bound decays.

**Conclusions:** Cellular geometry is a major source of systematic uncertainty in in vitro TRT dosimetry, while inter-code differences between Geant4 and MCNP6.2 are almost negligible. Source localization directly affects the absorbed dose in the nucleus in relation with the cell geometry that is adopted. The results provide guidance for geometry choice and underscore the need for standardization of in vitro dosimetry in TRT.

## Introduction

Targeted radionuclide therapy (TRT) has emerged as an important therapeutic option in modern oncological care, with several approved therapeutic agents demonstrating improved outcomes for patients with neuroendocrine, prostate and liver tumors. Phase III trials such as NETTER-1, VISION and SARAH established [^177^Lu]Lu-DOTATE, [^177^Lu]Lu-PSMA-617 and ^90^Y microsphere radioembolization as important treatment options for advanced midgut neuroendocrine tumors, metastatic castration-resistant prostate cancer and unresectable hepatocellular carcinoma, respectively [1–4]. The expansion of theranostics, i.e., the pairing of diagnostic and therapeutic radionuclides sharing similar chemical properties, has also stimulated the investigation of new therapeutic radionuclides beyond ^177^Lu and ^90^Y such as ^161^Tb, ^123^I, ^125^I, ^131^I, ^111^In, ^103^Pd, ^109^Pd, ^165^Er, ^166^Ho, ^212^Pb and ^225^Ac [5–10]. A first-in-class clinical trial with [^161^Tb]Tb-PSMA-617 has further underscored the translational momentum of ^161^Tb [6]. The role of dosimetry in TRT has evolved from a regulatory requirement into a fundamental tool for treatment optimization, personalization of administered activity, and the biological interpretation of radiation response, that foster the establishment of robust dose-effect relationships [11–13]. This dose-effect relationship is well established in radioembolization for hepatocellular carcinoma, where both the SARAH dosimetric analysis on a sub-population and the randomized DOSISPHERE-01 trial demonstrated a clear association between higher tumor-absorbed doses and improved clinical outcomes, including objective tumor response and overall survival [14–16].

Prior to clinical translation, most novel radiopharmaceuticals are characterized through in vitro experiments designed to quantify cellular uptake kinetics, radiobiological response, and therapeutic efficacy [17]. These studies employ clonogenic survival assays alongside viability assays and DNA damage assessment based on markers such as γH2AX foci to establish dose-effect relationships [10,17,18]. However, meaningful dose-effect relationships can only be established if the delivered absorbed dose is accurately quantified. Without reliable cellular dosimetry, differences in biological outcome cannot be confidently attributed to differences in radiopharmaceuticals (e.g., affinity, retention etc.), absorbed dose, physical characteristics of radiation, or intracellular targeting [19,20]. This challenge is particularly relevant to TRT because heterogenous accumulation of the radiopharmaceutical at the cellular level produces pronounced spatial variations in absorbed dose distribution [10,19].

The theoretical framework used for absorbed dose calculations in nuclear medicine is the Medical Internal Radiation Dose (MIRD) formalism. In the MIRD schema, the mean absorbed dose delivered to a target region is expressed as the product of the time-integrated activity in a source region and an S-value, which represents the mean absorbed dose per nuclear transformation from a specified source to a specified target [21]. At the cellular level, S-values can be calculated for targets such as the whole cell, nucleus, cytoplasm, cell membrane and other intracellular compartments [22]. These cellular S-values constitute the fundamental dosimetric quantities required to interpret radiobiological experiments and allow for quantitative dose-effect modeling in TRT preclinical studies [21]. Although analytical tools such as MIRDcell provide cellular S-values based on simplified geometries [23,24], Monte Carlo simulations enable the modeling of more complex cellular structures and source distributions [19,25].

Recent developments in MC-based cellular dosimetry have increasingly focused on improving the geometric and biological realism of dosimetric models. Explicit descriptions of cell morphology, multicellular arrangement, and heterogenous activity distributions have been shown to influence microscopic absorbed dose caclulations and the interpretation of in vitro dose-effect relationships [19,20,26,27]. Similarly, comparisons between ^161^Tb and ^177^Lu have demonstrated the importance of short-range electron emissions for microscopic energy deposition, whereas studies of α-emitting radionuclides have highlighted the strong dependence of absorbed dose on the intracellular localization [9,28–30].

Despite these advances, the geometric representation of conventional two-dimensional in vitro cell cultures remains inconsistent. Published studies employ models ranging from isolated spherical cells and homogeneous monolayers to image-derived morphologies and explicit multicellular populations, with different assumptions regarding cell shape, size, spatial arrangement, and radionuclide localization [31]. Consequently, differences in reported S-values may arise not only from radionuclide emission characteristics but also from the adopted geometric model. Previous studies have demonstrated that deviations from idealized spherical geometries can substantially influence microscopic absorbed dose calculations [32–34]; however, no broadly accepted approach exists for representing conventional two-dimensional cell culture assays.

In this work, we systematically investigate the influence of cellular geometry, morphology, and radionuclide localization on cellular S-values using two independent Monte Carlo radiation transport codes, Geant4 and MCNP6.2. Simplified monolayer models are compared with explicit populations of spherical and adherent cells under both extracellular and targeted irradiation scenarios. Population-averaged S-values are calculated for clinically relevant β-emitting (^177^Lu, ^161^Tb, ^90^Y, and ^166^Ho) and α-emitting (^212^Pb and the ^225^Ac decay chains) radionuclides. By quantifying the relative contributions of these parameters, this work provides practical guidance toward the standardization of in vitro dosimetric methods for preclinical targeted radionuclide therapy.

## Materials and Methods

### Monte Carlo simulation toolkits

Radiation transport simulations were carried out with two independent general-purpose Monte Carlo codes, Geant4 (version 11.3.1) [35–37] and MCNP6.2 [38], to allow cross-validation of the dosimetric results. The Livermore low-energy electromagnetic physics constructor (G4EmLivermorePhysics) was used in Geant4, whereas MCNP6.2 simulations relied on the default condensed history (CH) transport model. The Livermore model depends on the publicly available evaluated data libraries EADL [39], EEDL [40], and EPDL97 [41] for atomic, electron, and photon interactions, respectively. MCNP6.2 simulations were run with the updated EPRDATA14 data library based on EPICS2014 cross-sections [42,43]. Both physics implementations are grounded on multiple scattering theories under the continuous slowing-down approximation (CSDA), which ensures a consistent underlying transport methodology and makes the two codes well suited for direct comparison.

Geant4-Livermore simulations used default parameter settings with a production cut of 250 eV, compared to MCNP’s default tracking cut of 1 keV. The CH approach offers an appropriate balance of physical accuracy and computational efficiency for absorbed dose calculations at spatial scales above the micrometer level, particularly when large particle histories (>10⁸ events) are required. It is also straightforward to apply across a wide range of materials (Z = 1–99), unlike Geant4-DNA track-structure (TS) models, which remain restricted to a limited set of predefined materials consisting of liquid water [44,45], gold [46,47], and DNA base molecules [48], with recent extensions to atmospheric species such as N₂, O₂, and CO₂ [49]. However, TS models yield substantially improved accuracy for sub-micrometer targets since CH models are known to overestimate mean energy deposition relative to TS models [50,51]. Adjustments to the tracking cut and step length can narrow this gap and bring CH results into closer agreement with the Option 2 and Option 4 dielectric models of Geant4-DNA [50], particularly for electrons. However, the precision gain from such refinements had a minor impact in 3D spheroid geometries relevant to targeted alpha therapy, due to the short path lengths of alpha particles in the 5–10 MeV kinetic energy range [52].

Energy deposition scoring differed between the two codes according to their respective capabilities. In MCNP6.2, the pulse height tally (F8) [53] was used to record energy deposition in each target volume of interest (monolayer, whole cell, nucleus, and membrane). In Geant4, energy deposition was obtained by explicitly tracking electron transport through geometries defined to match those in MCNP6.2 identically. S-values (Gy/Bq · s) were derived by dividing the total deposited energy by the target mass and the total number of simulated decays.

### Well geometry

The simulation geometry replicated a well from CORNING 96-well, flat-bottomed polystyrene plate (catalog number 3596), containing 100 μL medium of liquid water. The polystyrene wall thickness was determined to be 1.07 mm, calculated from the subtraction between the center-to-center distance of neighboring wells and the nominal well diameter. Additionally, the bottom diameter was set to 6.35 mm and the top diameter 6.86 mm with a total working height of 10.67 mm, resulting in a truncated cone geometry instead of the more common cylindrical geometries [54]. The well geometry is illustrated in Figure 1.

**Figure 1.**
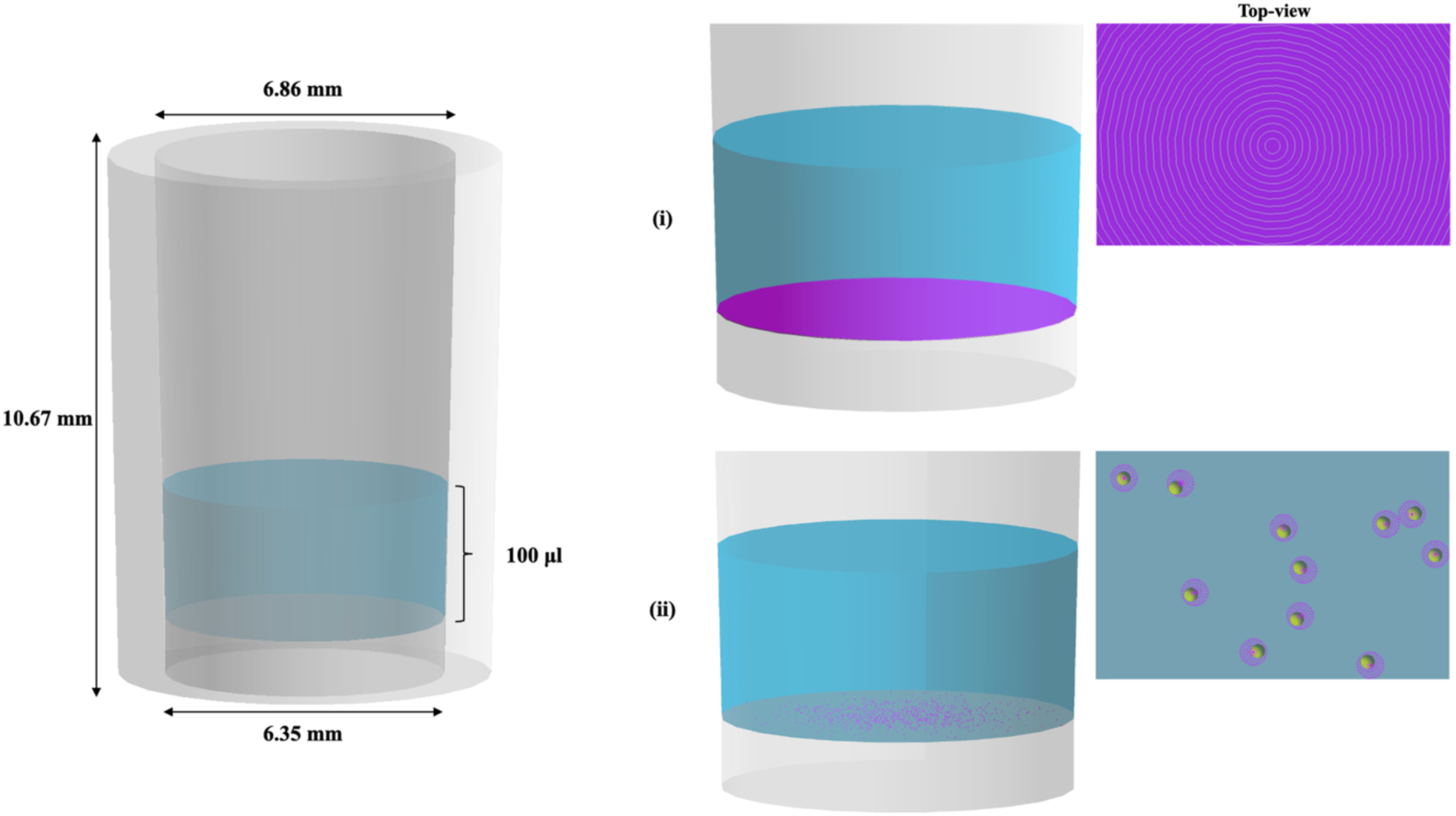
Illustration of modeled well geometry, containing 100 μL culture medium. (i) Monolayer model: 15 μm-thick cell layer with 15 μm concentric radial bins. (ii) Individual cell model: 1000 spherical cells (15.0 μm diameter, 7.5 μm nucleus diameter, 10.0 nm membrane thickness) with random nucleus placement.

### Cellular geometry models

Two approaches were implemented to represent cellular targets at the well bottom, differing in complexity and biological realism. A schematic representation of the each approach is provided in Figure 1.

(i) Monolayer model: The first approach represented the cellular targets as a uniform disk-shaped monolayer composed of water and positioned at the bottom of the well. Energy deposition was scored radially from the well center in concentric bins of 15 μm, corresponding to a reference cell diameter of 15 μm. The height of the monolayer was set to 15 μm. Furthermore, an additional midplane was introduced with a total height of 7.5 μm, to match the location of the cell nuclei within a cell colony and served as the primary scoring volume of interest. All S-values reported for the monolayer model were calculated using energy deposition in this central layer, hereafter referred to as the Layer.

(ii) Individual cell model: A realistic cell population of 1000 spherical cells was distributed at the well bottom following a two-dimensional Gaussian distribution (μ = well center, σ = 1 mm). This distribution pattern, validated against microscopy observations of experimental cell cultures, resulted in a higher cell density at the center of the well, with density decreasing toward the periphery. Each cell incorporated three distinct compartments: cytoplasm (bulk cell volume) composed of liquid water 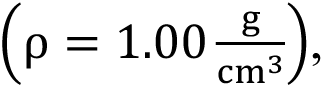 cell membrane of 10 nm thickness composed of lipid material 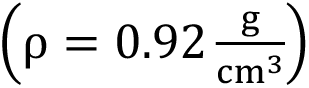 as defined in the ICRU Report 46 [55] and finally a spherical nucleus of liquid water. The nucleus diameter was assumed to be half of the cellular diameter as a simplifying assumption throughout this study. The nucleus was positioned randomly within each cell to account for the natural variability in nucleus localization observed in cell culture assays. All cellular compartments were defined as separate (Geant4) sensitive detectors, enabling for assessment of both whole cellular and critical target (nucleus or membrane) absorbed dose.

In both geometric representations of the cellular targets a 5-nm gap above the well bottom was introduced. The rationale for this assumption is that cells attach to the well surface through focal adhesions rather than through continuous membrane contact. Consequently, a nanoscale cell–substrate gap is maintained over much of the basal membrane due to the presence of the glycocalyx, extracellular proteins, hydration forces, and membrane mechanics [56,57].

### Adherent cell geometries

Acknowledging that spherical cell geometries based on the conventional MIRD formalism inadequately represent the morphology of adherent cells, two alternative geometries were evaluated: flattened ellipsoidal [58] and truncated cone structures [19]. To isolate the influence of the outer cell morphology on absorbed dose calculations, an identical ellipsoidal nucleus geometry was used for both the ellipsoidal and truncated-cone cell models. Consequently, only the cytoplasm and membrane regions differed between these two attached-cell representations. Both geometries employed a fixed cell height of 5.0 μm and an ellipsoidal nucleus with height of 4.0 μm. These dimensions were selected as representative modeling assumptions, based on published microscopy measurements of adherent cell colonies [29], rather than focusing on a specific cell line. The remaining dimensions were adjusted to preserve equivalent volumes to spherical cells across a diameter range of 10-20 μm, representing the typical cell size variability among most common cancer cell lines. These adherent geometries retained the same structure (cytoplasm, membrane, nucleus) and material definitions as the spherical cells. Complete dimensional overview of the cell geometries is provided in Table 1 and a realistic illustration of the implemented geometries in

**Table 1.**
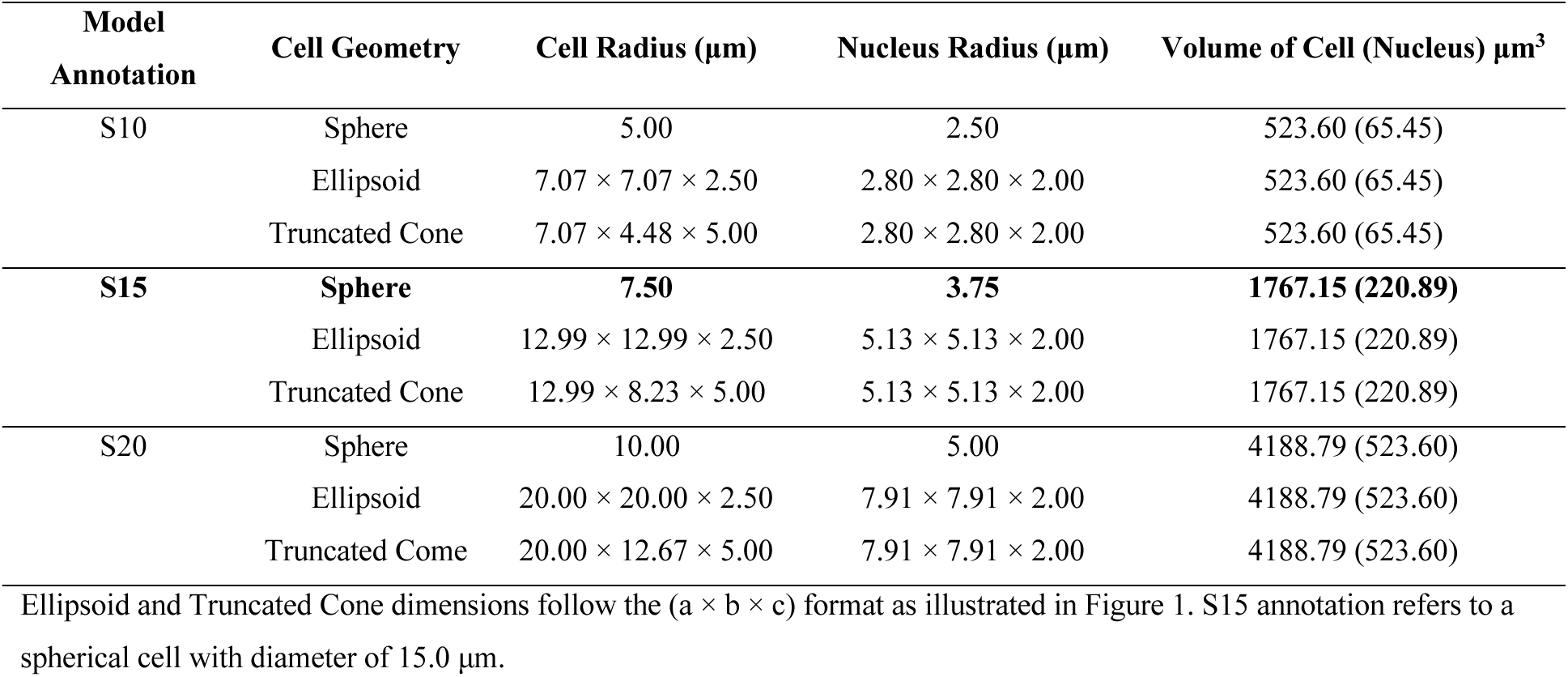
Geometrical parameters of the spherical and ellipsoidal and truncated cone cell models.

| **Model Annotation** | **Cell Geometry** | **Cell Radius (µm)** | **Nucleus Radius (µm)** | **Volume of Cell (Nucleus) µm<sup>3</sup>** |
|---|---|---|---|---|
| S10 | Sphere | 5.00 | 2.50 | 523.60 (65.45) |
|  | Ellipsoid | 7.07 × 7.07 × 2.50 | 2.80 × 2.80 × 2.00 | 523.60 (65.45) |
|  | Truncated Cone | 7.07 × 4.48 × 5.00 | 2.80 × 2.80 × 2.00 | 523.60 (65.45) |
| **S15** | **Sphere** | **7.50** | **3.75** | **1767.15 (220.89)** |
|  | Ellipsoid | 12.99 × 12.99 × 2.50 | 5.13 × 5.13 × 2.00 | 1767.15 (220.89) |
|  | Truncated Cone | 12.99 × 8.23 × 5.00 | 5.13 × 5.13 × 2.00 | 1767.15 (220.89) |
| S20 | Sphere | 10.00 | 5.00 | 4188.79 (523.60) |
|  | Ellipsoid | 20.00 × 20.00 × 2.50 | 7.91 × 7.91 × 2.00 | 4188.79 (523.60) |
|  | Truncated Come | 20.00 × 12.67 × 5.00 | 7.91 × 7.91 × 2.00 | 4188.79 (523.60) |

Ellipsoid and Truncated Cone dimensions follow the (a × b × c) format as illustrated in Figure 1. S15 annotation refers to a spherical cell with diameter of 15.0 µm.

Figure 2. The spherical cell model with diameter 15.0 μm (S15) was used as the reference geometry for the results presented in Figures 4-7, while the influence of the cell size and morphology was investigated separately.

**Figure 2.**
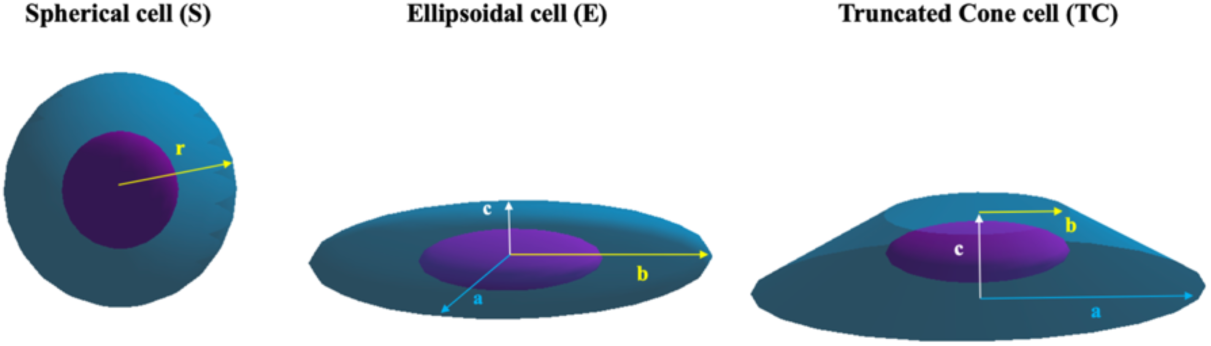
Geometrical representation of the three cellular shapes investigated in this study. The illustration shows a spherical cell with spherical nucleus, an ellipsoidal cell with ellipsoidal nucleus and a truncated cone cell with the same ellipsoidal nucleus.

### Irradiation scenarios

Two distinct irradiation scenarios were simulated, each employing different geometry models described above.

#### Medium irradiation

Activity uniformly distributed throughout 100 μL culture medium, representing extracellular radionuclide exposure with non-targeted radioisotopes or early time points before cellular uptake [19]. This scenario was evaluated using both geometric approaches:

(1) the simplified monolayer to establish baseline dosimetry with computational efficiency, and

(2) the individual cell model in suspension and adhesion to assess the impact of realistic cell placement and absorbed dose heterogeneity across the cell population.

#### Targeted irradiation

Two subcellular localization patterns representing specific radionuclide binding and internalization were evaluated using the individual cell models for suspension (spherical cells) and adhesion (ellipsoid and truncated cone cells): 1) Membrane-bound activity (N←CM): activity positioned at random on each cell membrane, representing receptor-targeted radiopharmaceuticals bound to cell surface with energy deposition scored in the nucleus; 2) Cytoplasmic internalization (N←Cy): activity uniformly distributed throughout the cytoplasm, representing internalized activity following endocytosis with energy deposition in the nucleus. In both targeted approaches all cells were labelled uniformly with the same number of decays.

To achieve statistically reliable absorbed dose calculations, 10^9^ decays were simulated for the uniform medium irradiation scenario and 10^8^ decays for the targeted irradiation scenarios. These simulations resulted in statistical uncertainties within 1% for both the whole cell and nucleus S-values. Due to the 10 nm thickness of the cell membrane and the relatively large mean free path with the default step length of Livermore physics list, uncertainties in the membrane S-values were up to 7% under uniform medium irradiation. All simulations were performed on a high-performance computing cluster provided by SURF, using up to 128 CPU cores.

### Radionuclide selection

Population averaged S-values 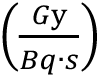 were calculated for six therapeutically relevant radionuclides with different emission characteristics: ^177^Lu, ^161^Tb, ^90^Y, ^166^Ho, ^212^Pb and ^225^Ac. This selection encompasses both conventional beta- and alpha-emitting radionuclides, enabling comparative assessment across particle types and energy ranges.

All daughters of the ^225^Ac and ^212^Pb decay chain were simulated on the same emission point by using the same random seed number, under the assumption of secular equilibrium. This hypothesis agrees with the default approach of the G4Ion class as well. The complete emission spectra of ICRP report 107 [59] was introduced for all radionuclides.

## Results

### 1. Medium irradiation

#### 1.1 Monolayer dosimetry

The radial S-value distributions in the midplane calculated with Geant4 and MCNP6.2 exhibited similar spatial trends for all investigated radionuclides (Figure 3a). S-values remained relatively constant across most of the well radius and decreased toward the well boundary (r > 3 mm). Near the boundary, S-values of ^177^Lu and ^161^Tb decreased by 40-50% relative to the central region. Differences between radionuclides in the radial distributions were observed. The plots for ^90^Y and ^166^Ho showed a more gradual decline with increasing radial distance, while ^212^Pb and ^225^Ac remained nearly constant over most of the well radius before decreasing sharply near the boundary. Larger statistical uncertainties were observed in the central radial bins across all investigated radionuclides. The shaded bands in Figure 3a represent the statistical unceratainty (±1σ), calculated as the standard error of the mean energy deposited per simulated decay.

**Figure 3.**
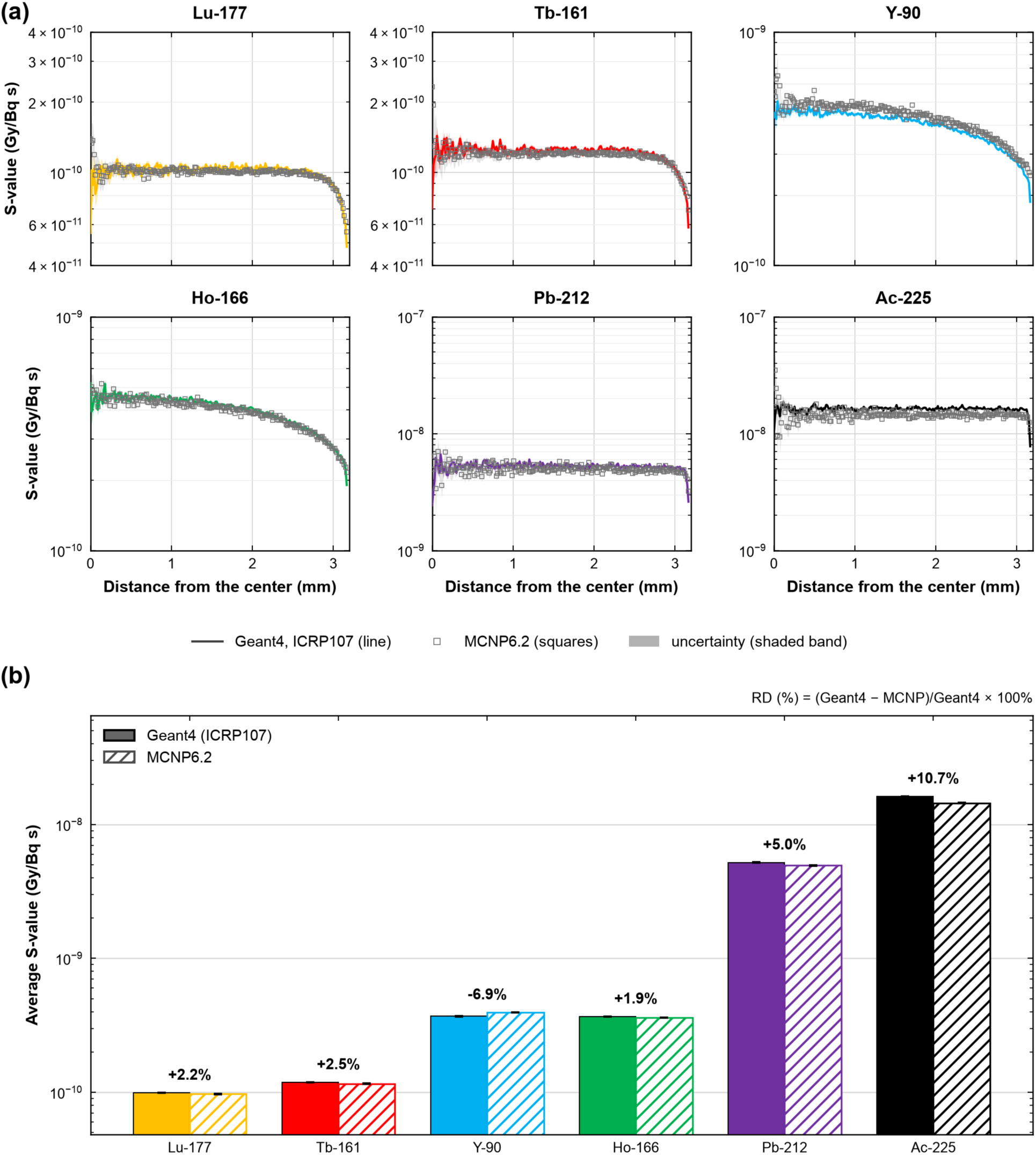
Radial and average S-values 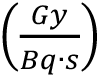 in the simplified monolayer model under uniform medium irradiation. (a) Radial distribution of the S-value for ^177^Lu, ^161^Tb, ^90^Y, ^166^Ho, ^212^Pb and ^225^Ac calculated with Geant4 (colored line) MCNP6.2 (squares), using 15.0 μm radial bins. Shade bands correspond to ±1σ, where σ is the standard error of the mean energy deposited per simulated decay (b) Corresponding average S-values per well calculated with Geant4 (filled column) and MCNP6.2 (dashed column). Plotted S-values correspond to the nucleus-equivalent middle layer used as the scoring volume with total height 7.5 μm.

**Figure 4.**
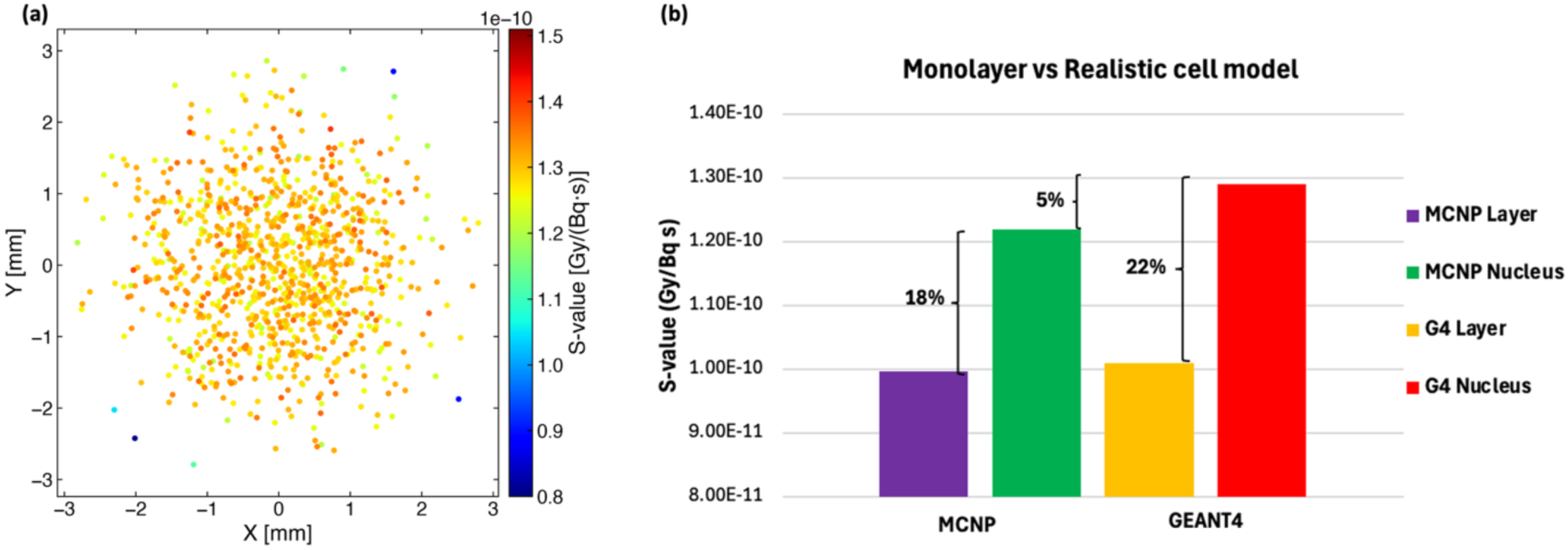
Impact of cellular geometry on S-values 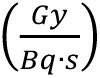 under uniform medium irradiation. (a) Distribution of nucleus S-values for ^177^Lu under uniform medium irradiation. (b) Comparison of average S-values calculated with Geant4 and MCNP6.2 for the monolayer and the spherical S15 model irradiated with ^177^Lu. The “Layer” annotation refers to the inner layer of the monolayer model that resembles the nuclei region and the “Nucleus” annotation to the nuclei in the spherical cell population.

Among the β-emitting radionuclides, the average S-value for ^161^Tb was 21% higher than that for ^177^Lu, whereas ^90^Y and ^166^Ho yielded average S-values approximately four-fold higher than ^177^Lu. The α-emitting decay chains ^212^Pb and ^225^Ac resulted in substantially higher average S-values, with ^225^Ac yielding an average S-value 3.4-fold greater than ^212^Pb.

The average well S-values calculated with Geant4 and MCNP6.2 differed by 2.2%, 2.5%, - 6.9%, 1.9%, 5.0%, and 10.7% for ^177^Lu, ^161^Tb, ^90^Y, ^166^Ho, ^212^Pb, and ^225^Ac, respectively (Figure 3b). Geant4 yielded higher average S-values than MCNP6.2 for all radionuclides except ^90^Y, for which MCNP6.2 produced a 6.9% higher value.

#### 1.2 Monolayer versus individual cell model

The transition from simplified monolayer geometry to the individual cell model revealed substantial dosimetric differences. The Gaussian distribution of spherical cells introduced spatial dose heterogeneity that was not captured by the monolayer approach. As an example, the per-nucleus S-value for the case of ^177^Lu adopting the S15 model is illustrated in Figure 4a.

Figure 4b shows the comparison between the monolayer and the individual cell model with nuclei as the main target of interest in the S15 model under uniform medium irradiation with ^177^Lu. The monolayer geometry underestimated the S-value by 18% with MCNP6.2 and by 22% with Geant4. Differences between the two Monte Carlo codes in the individual cell model were in the order of 5%.

Figure 5 summarizes the average S-values for the whole cell, nucleus and membrane targets with the spherical S15 model for reference under uniform medium irradiation. The relative contribution of β-particles, Auger electrons (AE) and internal conversion electrons (CE) is shown separately for all beta emitters. An additional plot showing the relative contribution of each daughter isotope in the ^212^Pb and ^225^Ac decay chain is provided for all targets of interest. For ^177^Lu, beta emissions contributed on average 91% of the total S-value in all targets, while CE accounted for approximately 9% and AE for less than 1%. For ^161^Tb, the relative contribution of the betas was on average 82%, whereas CE accounted for approximately 18% and AE for less than 1% of the total S-value in most cases, increasing to 4% for the membrane targets. The corresponding average S-values for ^161^Tb were 31% higher than those for ^177^Lu for the whole cell and nucleus, and 46% higher for the membrane target.

**Figure 5.**
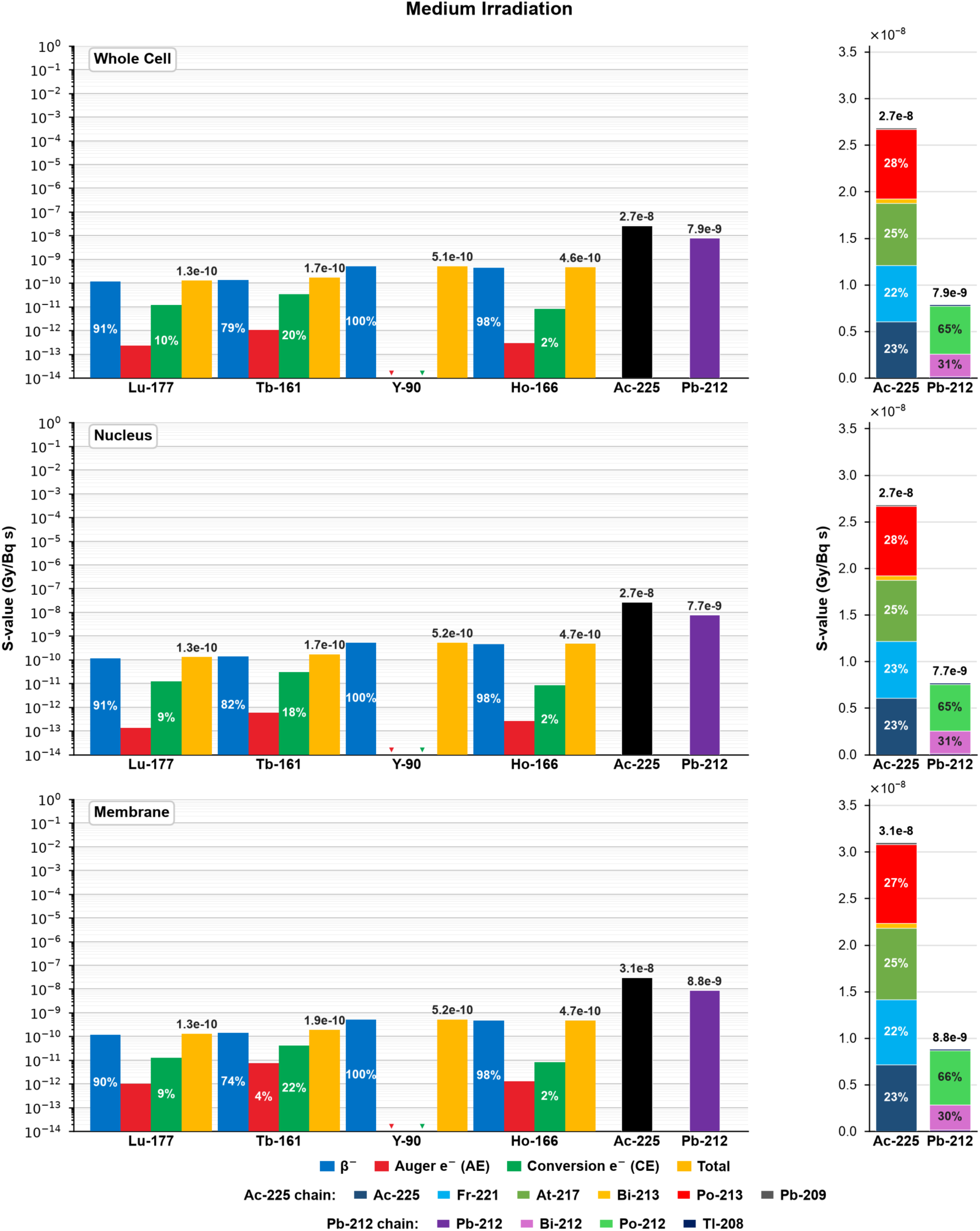
Impact of radionuclide selection on cellular dosimetry under uniform medium irradiation using the spherical S15 model as reference. **Left panels:** Average S-values for the whole cell, nucleus, and membrane targets are shown for ^177^Lu, ^161^Tb, ^90^Y, ^166^Ho, ^225^Ac, and ^212^Pb. For ^177^Lu, ^161^Tb, ^90^Y and ^166^Ho, the relative contributions of β-particles, Auger electrons (AE), and internal conversion electrons (CE) to the total S-value are indicated as percentages within each column. Percentages lower than 1% are not shown. For ^225^Ac and ^212^Pb, the illustrated S-value represent the combined contribution of all daughter isotopes in the respective decay chains. **Right panels:** Relative contributions of individual isotopes in the ^225^Ac and ^212^Pb are shown as stacked bars.

For ^90^Y, betas accounted for 100% of the S-values for all targets. Similarly, for ^166^Ho, betas contributed on average 98%, with CE accounting for the remaining 2% and AE contributing a negligible fraction. The average S-values for ^90^Y were on average 11% higher than those for ^166^Ho across the investigated targets. The S-values of ^90^Y and ^166^Ho were approximately four times higher than the ones of ^177^Lu and three times higher than the ones of ^161^Tb.

The contributions of individual daughters of the ^225^Ac and ^212^Pb decay chains are shown in Figure 5 for the whole cell, nucleus, and membrane targets. For the ^225^Ac chain, the largest individual contributions were from ^213^Po (28%), ^217^At (25%), ^221^Fr (23%), and ^225^Ac (23%), while the remaining decay products contributed only marginally. For the ^212^Pb chain, ^212^Po accounted for 65% of the total S-value and ^212^Bi for 31%, with the remaining contribution arising from other decay products. The average S-values obtained for the complete ^225^Ac chain were 3.4-fold higher than those for the ^212^Pb chain across the three target regions.

#### 1.3 Impact of cell geometry and diameter under uniform medium irradiation

A common observation in the 2D cell culture assays was the variability in cell size and morphology across all cancer cell lines. To evaluate their potential impact on cellular dosimetry, simulations were performed using spherical, ellipsoidal and truncated cone geometries with dimensions described in Table 1. The effects of cell diameter and geometry on the calculated nucleus S-values are summarized in Table 2.

**Table 2.**
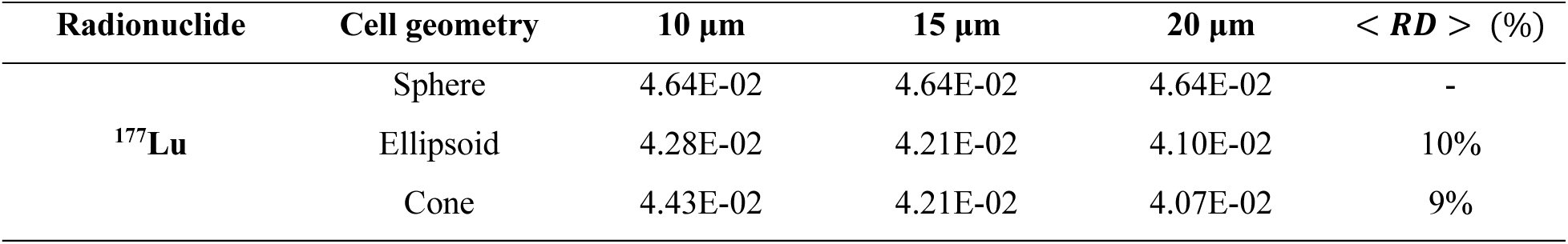
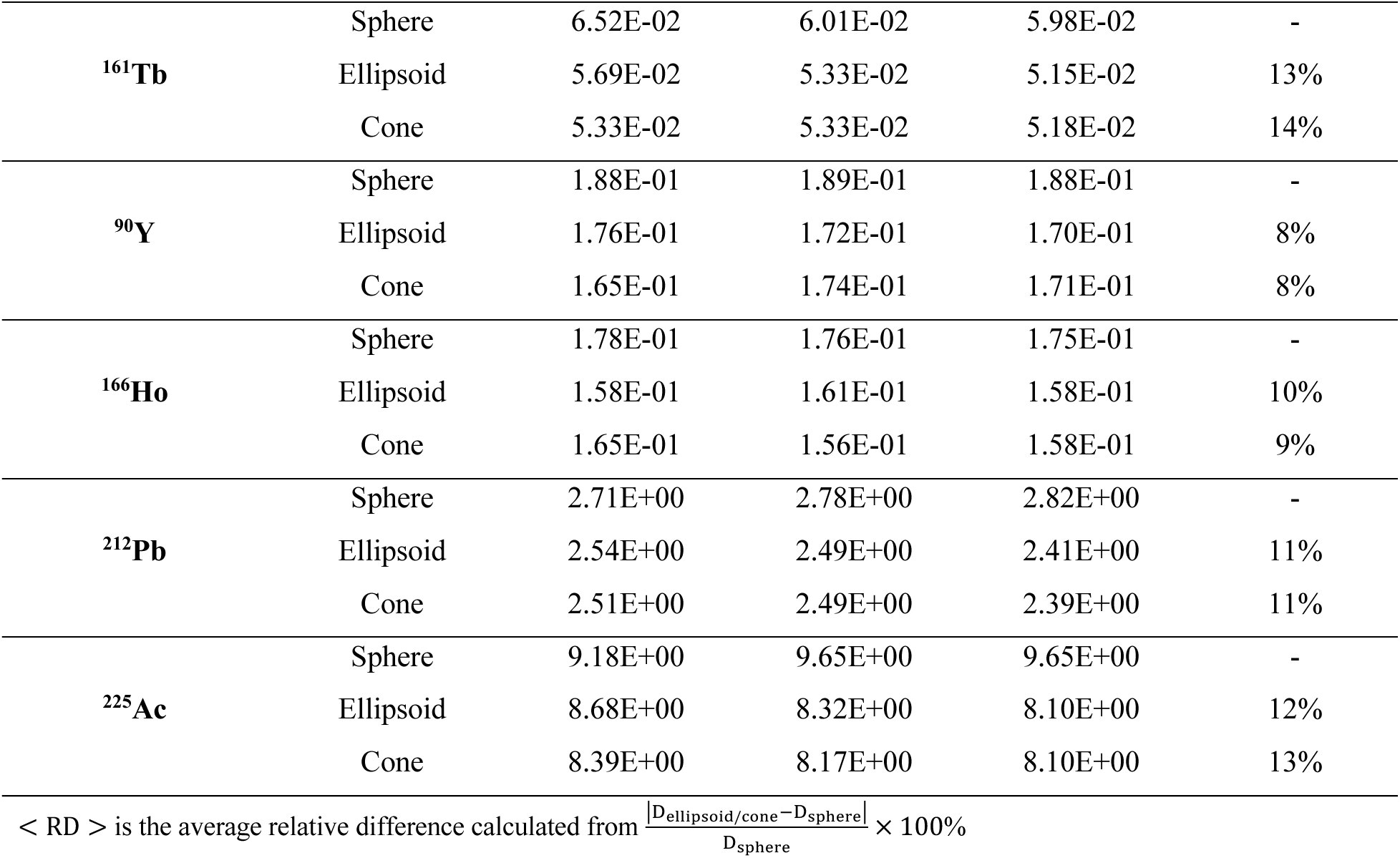
Impact of cell size and geometry on absorbed dose per activity concentration (Nucleus←Medium) 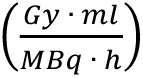 under uniform medium irradiation. All calculations are based on a 100 μl source volume and the complete ICRP107 emission spectra [59].

| **Radionuclide** | **Cell geometry** | **10 µm** | **15 µm** | **20 µm** | < ***RD*** > (%) |
|---|---|---|---|---|---|
| **<sup>177</sup>Lu** | Sphere | 4.64E-02 | 4.64E-02 | 4.64E-02 | - |
|  | Ellipsoid | 4.28E-02 | 4.21E-02 | 4.10E-02 | 10% |
|  | Cone | 4.43E-02 | 4.21E-02 | 4.07E-02 | 9% |
| **<sup>161</sup>Tb** | Sphere | 6.52E-02 | 6.01E-02 | 5.98E-02 | - |
|  | Ellipsoid | 5.69E-02 | 5.33E-02 | 5.15E-02 | 13% |
|  | Cone | 5.33E-02 | 5.33E-02 | 5.18E-02 | 14% |
| **<sup>90</sup>Y** | Sphere | 1.88E-01 | 1.89E-01 | 1.88E-01 | - |
|  | Ellipsoid | 1.76E-01 | 1.72E-01 | 1.70E-01 | 8% |
|  | Cone | 1.65E-01 | 1.74E-01 | 1.71E-01 | 8% |
| **<sup>166</sup>Ho** | Sphere | 1.78E-01 | 1.76E-01 | 1.75E-01 | - |
|  | Ellipsoid | 1.58E-01 | 1.61E-01 | 1.58E-01 | 10% |
|  | Cone | 1.65E-01 | 1.56E-01 | 1.58E-01 | 9% |
| **<sup>212</sup>Pb** | Sphere | 2.71E+00 | 2.78E+00 | 2.82E+00 | - |
|  | Ellipsoid | 2.54E+00 | 2.49E+00 | 2.41E+00 | 11% |
|  | Cone | 2.51E+00 | 2.49E+00 | 2.39E+00 | 11% |
| **<sup>225</sup>Ac** | Sphere | 9.18E+00 | 9.65E+00 | 9.65E+00 | - |
|  | Ellipsoid | 8.68E+00 | 8.32E+00 | 8.10E+00 | 12% |
|  | Cone | 8.39E+00 | 8.17E+00 | 8.10E+00 | 13% |

< RD > is the average relative difference calculated from $\frac{|D_{ellipsoid/cone}-D_{sphere}|}{D_{sphere}}$ × 100%

Across all radionuclides, increasing the cell diameter resulted in S-value deviations of less than 10% within the investigated size range. The S-values obtained using ellipsoidal and truncated-cone geometries differed by less than 3% across all radionuclides. Compared with spherical cells, the two adherent cell geometries yielded an average reduction in nucleus S-values of approximately 11%. The magnitude of the calculated S-values also varied substantially between radionuclides following the trends seen in Figure 5. Specifically, for alpha emitters in spherical cells, the increase in the cell diameter resulted in an increase in the nucleus S-value; this disagrees with the trend observed with beta emitters in spherical and adherent cell geometries.

For practical application to 2D cell culture experiments, the calculated S-values were converted to dose rates per unit activity concentration 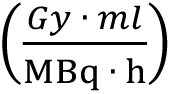 by multiplying them with the activity corresponding to 1 MBq in the 100 μL source volume and converting seconds to hours (Table 2). This format allows the dosimetric results to be directly related to experimentally administered activity concentrations. To obtain the absorbed dose over a defined experimental period, the activity concentration should be combined with the corresponding time-integrated activity according to the MIRD formalism. The corresponding unconverted S-values are provided in the Supplementary Material (Table S1).

### 2. Targeted irradiation

#### 2.1 Membrane-bound and internalized radioactivity

Assuming a uniform distribution of activity across all cells, average S-values were calculated for membrane-bound and cytoplasmic source localizations in the realistic two-dimensional cell population using the spherical model S15 for reference.

Figure 6 presents the population-averaged S-values for whole-cell, nucleus, and membrane targets under membrane-bound activity localisation. For ^177^Lu, Auger electrons (AE) contributed 71% of the membrane S-value but only 1% of the nucleus S-value, whereas conversion electrons (CE) accounted for 13% of the latter. For ^161^Tb, AE contributed 83% of the membrane S-value, while CE accounted for 74% of the nucleus S-value. Consequently, ^161^Tb produced 3.3-fold and 6.0-fold higher nucleus and membrane S-values, respectively, than ^177^Lu. For ^90^Y, β-particles dominated the S-values across all target regions. In contrast, for ^166^Ho, AE accounted for 92% of the membrane S-value and CE for 34% of the nucleus S-value, with corresponding S-values 21-fold and 1.8-fold higher than those of ^90^Y. For ^225^Ac (Figure 6, left panel), the four α-emitting daughters contributed 30% (^225^Ac), 26% (^221^Fr), 24% (^217^At), and 20% (^213^Po) of the total S-value, while β-emissions accounted for 1%. For ^212^Pb, ^212^Bi and ^212^Po contributed 43% and 56% of the total S-value, respectively. The comparison of average S-values revealed that ^225^Ac yielded S-values 335% (4.3-fold) higher in the nucleus and 289% (3.9-fold) higher in the membrane than ^212^Pb.

**Figure 6.**
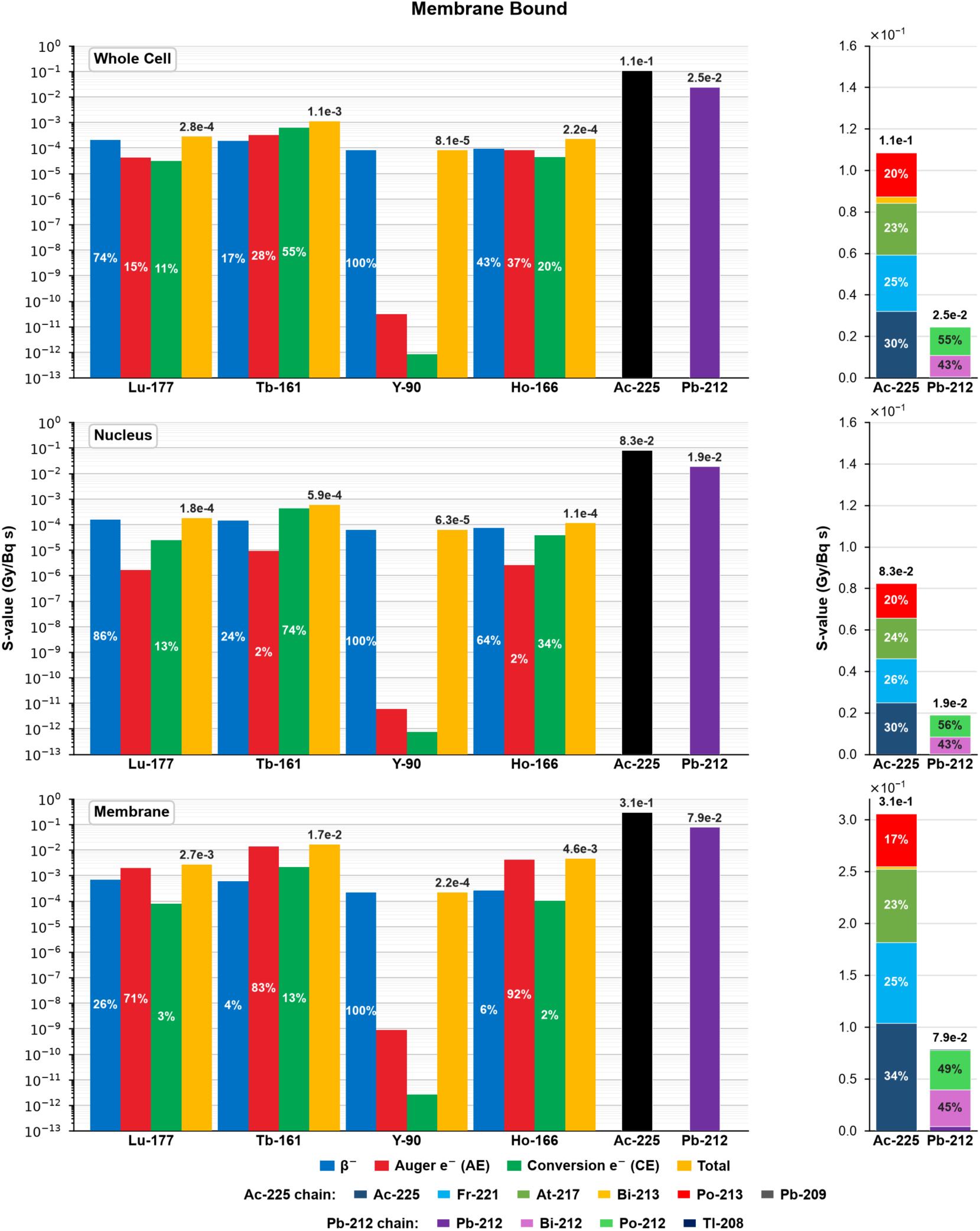
Impact of radionuclide selection on cellular dosimetry for membrane bound source localization using the spherical S15 model as reference. **Left panels:** Average S-values for the whoel cell, nucleus, and membrane targets are shown for ^177^Lu, ^161^Tb, ^90^Y, ^166^Ho, ^225^Ac, and ^212^Pb. For ^177^Lu, ^161^Tb, ^90^Y and ^166^Ho, the relative contributions of β-particles, Auger electrons (AE), and internal conversion electrons (CE) to the total S-value are indicated as percentages within each column. Percentages lower than 1% are not shown. For ^225^Ac and ^212^Pb, the illustrated S-value represent the combined contribution of all daughter isotopes in the respective decay chains. **Right panels:** Relative contributions of individual isotopes in the ^225^Ac and ^212^Pb are shown as stacked bars.

**Figure 7.**
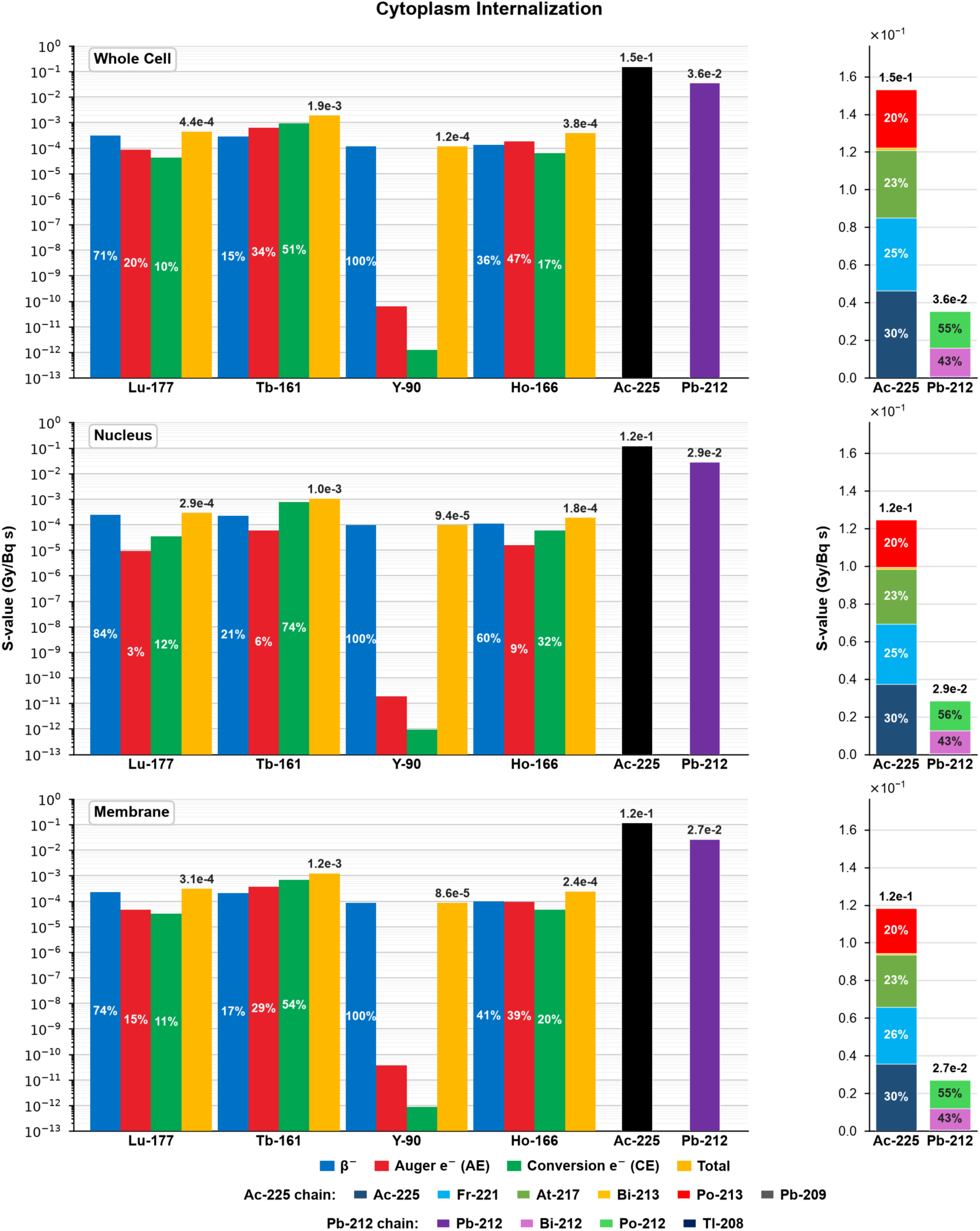
Impact of radionuclide selection on cellular dosimetry for cytoplasmic source localization using the spherical S15 model as reference. **Left panels:** Average S-values for the whole cell, nucleus, and membrane targets are shown for ^177^Lu, ^161^Tb, ^90^Y, ^166^Ho, ^225^Ac, and ^212^Pb. For ^177^Lu, ^161^Tb, ^90^Y and ^166^Ho, the relative contributions of β-particles, Auger electrons (AE), and internal conversion electrons (CE) to the total S-value are indicated as percentages within each column. Percentages lower than 1% are not shown. For ^225^Ac and ^212^Pb, the illustrated S-value represent the combined contribution of all daughter isotopes in the respective decay chains. **Right panels:** Relative contributions of individual isotopes in the ^225^Ac and ^212^Pb are shown as stacked bars.

Following cytoplasmic internalisation (Figure 7), the relative particle contributions changed. For ^177^Lu, β-particles dominated the nucleus and membrane S-values, contributing 84% and 74%, respectively. In contrast, CE were the predominant contributors for ^161^Tb, accounting for 74% of the nucleus and 54% of the membrane S-value. Compared with ^177^Lu, ^161^Tb produced 3.6-fold higher nucleus and 4.0-fold higher membrane S-values. For ^166^Ho, AE contributed 9% of the nuclues and 39% of the membrane S-value, while CE accounted for 32% and 20%, respectively. Compared with ^90^Y, ^166^Ho yielded 1.9-fold and 2.8-fold higher nucleus and membrane S-values, respectively. The relative contributions of the individual decay-chain members remained largely unchanged following cytoplasmic internalisation, with ^225^Ac producing approximately 4.4-fold higher S-values than ^212^Pb across all target regions.

#### 2.2 Effect of cell geometry and diameter variability in TRT

To assess the relative effects of cell geometry, cell diameter, and radionuclide selection on cellular dosimetry, nucleus S-values were compared for membrane-bound (Table 3) and cytoplasmic (Table 4) source localization.

**Table 3.** Impact of cell size and geometry on S (Nucleus←Cell Membrane) 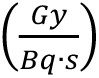 for membrane bound decays. All calculations are based on the complete ICRP107 emission spectra [59].

| **Radionuclide** | **Cell geometry** | **10 µm** | **15 µm** | **20 µm** |
|---|---|---|---|---|
| **<sup>177</sup>Lu** | Sphere | 4.13E-04 | 1.80E-04 | 1.01E-04 |
|  | Ellipsoid | 3.65E-04 | 1.34E-04 | 6.61E-05 |
|  | RD % | 12% | 26% | 35% |
|  | Cone | 3.98E-04 | 1.71E-04 | 9.10E-05 |
|  | RD% | 4% | 5% | 10% |
|  | Cone<sub>top+latteral</sub> | 3.92E-04 | 1.66E-04 | 8.94E-05 |
|  | RD% | 5% | 8% | 11% |
| **<sup>161</sup>Tb** | Sphere | 1.61E-03 | 5.87E-04 | 2.90E-04 |
|  | Ellipsoid | 1.37E-03 | 4.31E-04 | 2.00E-04 |
|  | RD % | 15% | 27% | 31% |
|  | Cone | 1.51E-03 | 5.80E-04 | 2.90E-04 |
|  | RD % | 6% | 1% | 0% |
|  | Cone<sub>top+latteral</sub> | 1.48E-03 | 5.62E-04 | 2.84E-04 |
|  | RD% | 8% | 4% | 2% |
| **<sup>90</sup>Y** | Sphere | 1.35E-04 | 6.27E-05 | 3.73E-05 |
|  | Ellipsoid | 1.19E-04 | 4.73E-05 | 2.50E-05 |
|  | RD % | 12% | 25% | 33% |
|  | Cone | 1.29E-04 | 5.88E-05 | 3.32E-05 |
|  | RD % | 4% | 6% | 11% |
|  | Cone<sub>top+latteral</sub> | 1.27E-04 | 5.73E-05 | 3.25E-05 |
|  | RD% | 6% | 9% | 13% |
| **<sup>166</sup>Ho** | Sphere | 4.43E-04 | 1.96E-04 | 1.04E-04 |
|  | Ellipsoid | 3.88E-04 | 1.37E-04 | 6.55E-05 |
|  | RD % | 12% | 30% | 37% |
|  | Cone | 4.20E-04 | 1.78E-04 | 9.22E-05 |
|  | RD % | 5% | 9% | 11% |
|  | Cone<sub>top+latteral</sub> | 4.14E-04 | 1.72E-04 | 9.04E-05 |
|  | RD% | 7% | 12% | 13% |
| **<sup>212</sup>Pb** | Sphere | 4.12E-02 | 1.90E-02 | 1.12E-02 |
|  | Ellipsoid | 3.64E-02 | 1.42E-02 | 7.27E-03 |
|  | RD % | 12% | 25% | 35% |
|  | Cone | 3.96E-02 | 1.78E-02 | 9.76E-03 |
|  | RD % | 4% | 6% | 13% |
|  | Cone<sub>top+latteral</sub> | 3.89E-02 | 1.73E-02 | 9.55E-03 |
|  | RD% | 6% | 9% | 15% |
| **<sup>225</sup>Ac** | Sphere | 1.80E-01 | 8.26E-02 | 4.88E-02 |
|  | Ellipsoid | 1.59E-01 | 6.22E-02 | 3.18E-02 |
|  | RD % | 12% | 25% | 35% |
|  | Cone | 1.73E-01 | 7.79E-02 | 4.62E-02 |
|  | RD % | 4% | 6% | 5% |
|  | Cone<sub>top+latteral</sub> | 1.70E-01 | 7.57E-02 | 4.17E-02 |
|  | RD% | 6% | 8% | 15% |

RD% is the relative difference calculated from $\frac{|S_{ellipsoid/cone}-S_{sphere}|}{S_{sphere}} \times 100\%$

**Table 4.** Impact of cell size and geometry on S (Nucleus←Cytoplasm) 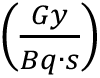 for cytoplasm internalized decays. All calculations are based on the complete ICRP107 emission spectra [59].

| **Radionuclide** | **Cell geometry** | **10 µm** | **15 µm** | **20 µm** |
|---|---|---|---|---|
| **<sup>177</sup>Lu** | Sphere | 6.82E-04 | 2.87E-04 | 1.58E-04 |
|  | Ellipsoid | 6.06E-04 | 2.20E-04 | 1.05E-04 |
|  | RD % | 11% | 23% | 34% |
|  | Cone | 6.17E-04 | 2.22E-04 | 1.07E-04 |
|  | RD % | 10% | 23% | 32% |
| **<sup>161</sup>Tb** | Sphere | 2.73E-03 | 1.04E-03 | 5.12E-04 |
|  | Ellipsoid | 2.39E-03 | 7.75E-04 | 3.40E-04 |
|  | RD % | 12% | 25% | 34% |
|  | Cone | 2.43E-03 | 7.84E-04 | 3.47E-04 |
|  | RD % | 11% | 25% | 32% |
| **<sup>90</sup>Y** | Sphere | 2.06E-04 | 9.37E-05 | 5.46E-05 |
|  | Ellipsoid | 1.83E-04 | 7.18E-05 | 3.63E-05 |
|  | RD % | 11% | 23% | 34% |
|  | Cone | 1.86E-04 | 7.25E-05 | 3.72E-05 |
|  | RD % | 10% | 23% | 32% |
| **<sup>166</sup>Ho** | Sphere | 7.24E-04 | 3.14E-04 | 1.68E-04 |
|  | Ellipsoid | 6.52E-04 | 2.35E-04 | 1.08E-04 |
|  | RD % | 10% | 25% | 36% |
|  | Cone | 6.62E-04 | 2.38E-04 | 1.10E-04 |
|  | RD % | 9% | 24% | 35% |
| **<sup>212</sup>Pb** | Sphere | 6.28E-02 | 2.86E-02 | 1.65E-02 |
|  | Ellipsoid | 5.58E-02 | 2.18E-02 | 1.09E-02 |
|  | RD % | 11% | 24% | 34% |
|  | Cone | 5.68E-02 | 2.20E-02 | 1.26E-02 |
|  | RD % | 10% | 23% | 24% |
| **<sup>225</sup>Ac** | Sphere | 2.73E-01 | 1.25E-01 | 7.20E-02 |
|  | Ellipsoid | 2.43E-01 | 9.50E-02 | 4.74E-02 |
|  | RD % | 11% | 24% | 34% |
|  | Cone | 2.47E-01 | 9.62E-02 | 4.81E-02 |
|  | RD % | 10% | 23% | 33% |

RD% is the relative difference calculated from $\frac{|S_{ellipsoid/cone}-S_{sphere}|}{S_{sphere}} \times 100\%$

For membrane-bound activity (Table 3), nucleus S-values decreased with increasing cell diameter for all investigated radionuclides. Compared with spherical cells, ellipsoidal geometries consistently yielded lower S-values, with relative reductions increasing from approximately 12% for 10 μm spherical cells (14 μm ellipsoidal cells) to 30-37% for 20 μm spherical cells (40 μm ellipsoidal cells). Similar relative differences were observed for all investigated radionuclides. In contrast, truncated-cone geometries produced smaller reductions relative to spherical cells, generally below 15%. Restricting the membrane-bound activity to the top and lateral surfaces of the truncated cone, excluding the bottom surface, resulted in further reductions of approximately 1–3% compared with the full-cone model in most cases, with a maximum difference of approximately 10% for ^225^Ac observed in the largest cells.

A similar dependence on the cell diameter was observed for cytoplasmic internalization (Table 4), with nucleus S-values decreasing as cell diameter increased across all radionuclides. Both ellipsoidal and truncated-cone geometries yielded lower S-values than the spherical cells. For ellipsoidal geometries, the reductions ranged from approximately 10–12% at 10 μm to 34–36% at 20 μm, with comparable relative differences across radionuclides. Unlike the membrane-bound configuration, ellipsoidal and truncated-cone geometries produced closely matching S-values, with differences generally below 3%. The largest difference occurred for ^212^Pb at 20 μm (40 μm ellipsoidal cells).

#### 2.3 Cross dose contribution in 2D cell populations with Geant4

The S-values reported in Sections 2.1 and 2.2 include both self-dose and cross-dose contributions from neighboring cells within the simulated two-dimensional population. For membrane-bound activity using the S15 model, nucleus cross-dose contributions ranged from 2.0% for ^161^Tb to 9.1% for ^90^Y, with intermediate values of 4.5%, 4.8%, 5.5%, and 4.7% for ^177^Lu, ^166^Ho, ^212^Pb, and ^225^Ac, respectively. For cytoplasmic internalization using the S15 model, nucleus cross-dose contributions ranged from 1.1% for ^161^Tb to 6.1% for ^90^Y, remaining below 5% for the other radionuclides. Across all radionuclides and both source localizations, self-dose was the dominant contributor to the nucleus S-value. Cross-dose fractions were consistently higher for the nucleus than for the whole cell, while membrane cross-dose contributions remained below 2.6%.

#### 2.4 Single cell and 2D-Colony comparison with MIRDcell

Cellular S-values calculated with Geant4 were compared with MIRDcell results for ^177^Lu and ^90^Y under membrane-bound and cytoplasmic source localizations. Comparisons were performed for isolated spherical cells and the two-dimensional cell populations. Detailed comparisons between Geant4 and MIRDcell for both the single-cell and two-dimensional colony configurations are provided in Supplementary Material (Tables S2-S5).

For single cells, Geant4 yielded higher self-dose S(N←CM) and S(N←Cyto) values than MIRDcell for ^177^Lu, with differences ranging from 6-13% depending on cell size. For ^90^Y, Geant4 values were consistently lower, differing by 3-6% from the corresponding MIRDcell results.

In the MIRDcell two-dimensional colony model (973 uniformly labelled cells, 180 μm centre-to-centre spacing), self-dose S-values differed by less than 1% from isolated-cell values. Geant4 generally yielded higher total S-values than MIRDcell, with differences of 0–32% for ^177^Lu and 1–27% for ^90^Y. The largest deviations occurred for membrane-bound activity in 20 μm cells (32% with ^177^Lu and 27% with ^90^Y), whereas differences for cytoplasmic activity remained below 7%.

## Discussion

The comparison between Geant4 and MCNP6.2 showed generally good agreement in the simplified monolayer model, with relative differences of 2.2% and 2.5% for ^177^Lu and ^161^Tb, respectively. Larger differences were observed for ^90^Y (−6.9%), ^212^Pb (5.0%), and ^225^Ac (10.7%), while ^166^Ho showed a difference of 1.9%. Previous benchmarking studies have demonstrated that Monte Carlo dosimetry results can depend on the implemented interaction models and simulation settings [54,60]. Although differences in electron transport models may become particularly relevant at low energies, the present results do not establish a direct relationship between electron energy and the magnitude of the observed discrepancies. Additionally, potential limitations in MCNP6.2 α-particle transport modelling should be acknowledged when interpreting the inter-code comparisons. Nevertheless, the overall agreement between the codes supports the consistency of the calculated S-values under the investigated conditions.

In the simplified monolayer model, all investigated radionuclides exhibited a decrease in S-values towards the well periphery, approaching approximately 50% for most radionuclides. This reduction reflects the finite extent of the radioactive medium, as peripheral scoring regions receive irradiation from fewer surrounding source locations than regions near the well center. Consequently, cells located near the well boundary receive a lower absorbed dose under uniform medium irradiation. The experimental significance of this effect depends on the spatial distribution of cells within the well, which may vary with seeding density, cell proliferation, and incubation time. Therefore, radial variation in S-values should be considered when relating simulated absorbed doses to in vitro experimental outcomes.

The observed radial distributions also illustrate the importance of particle range when comparing radionuclides at different spatial scales. In small cellular or tumor models, the shorter range of α-particles can favor localised energy deposition, whereas a larger fraction of the energy emitted by high-energy β-particles, such as those from ^90^Y, may escape the target volume. However, the longer range of β-particles can become advantageous in larger or heterogeneously targeted tumors by enabling crossfire irradiation of neighboring cells. Consequently, the radial distribution of S-values depends on both the radionuclide emission characteristics and the spatial extent of the radioactive medium.

The geometric representation of the cell culture produced systematic differences in calculated absorbed dose. Under uniform medium irradiation, the simplified monolayer model underestimated nucleus S-values by approximately 18–22% compared with explicit three-dimensional cell populations. This discrepancy arises because the monolayer approximation neglects the spatial gaps between cells within the colony, through which emitted particles can contribute additionally to the absorbed dose of neighboring cells. For cell lines achieving confluent well coverage, the monolayer remains a practical approximation. The main advantage of this geometry is that it can be easily adapted to larger well geometries and serves as a suitable geometry for experimental validation of absorbed dose by placing a Thermo-Luminescent Dosimeter (TLD) at the well bottom [61]. However, for sparse cultures or protocols involving a limited number of cells, the individual cell model is more appropriate.

The influence of cellular geometry became more pronounced for membrane-bound and cytoplasmic source localizations. In both configurations, nucleus S-values decreased with increasing cell size, while adherent-cell geometries yielded S-values up to 37% lower than spherical models. Importantly, the relative reductions were similar across all investigated radionuclides, including β-emitters and α-emitting decay chains. This suggests that the influence of geometric assumptions on nucleus S-values is largely independent of the emission spectra. Consequently, cell geometry represents a major source of variation in cellular dosimetry, particularly when spherical models are used to approximate adherent cells.

The comparison between the two adherent-cell geometries revealed an important distinction between source localizations. For cytoplasmic internalization, ellipsoidal and truncated-cone models produced closely matching nucleus S-values in most cases, suggesting that their similar cell volumes and heights result in comparable source-to-nucleus distance distributions. Thus, representing the flattened morphology of adherent cells appeared more important than the specific choice between these two geometries.

In contrast, membrane-bound irradiation showed greater sensitivity to cell shape, with ellipsoidal models producing larger reductions in nuclear S-values than truncated cones. This may be attributed to differences in membrane-to-nucleus distances, particularly relevant for short-range electrons. The flat surfaces of truncated cones position a greater fraction of membrane-bound activity close to the nucleus, whereas ellipsoids exhibit a more gradual variation in source-to-target distances. The reductions observed for ellipsoidal cells were comparable to those reported for image-derived polygonal geometries [19], supporting their use as a practical alternative to spherical models for adherent-cell dosimetry.

Within this context, the sixfold higher membrane S-value of ^161^Tb relative to ^177^Lu under membrane-bound irradiation is consistent with previous findings. Using the CELLDOSE code in a cluster of 19 spherical cells, Larouze and co-workers [62] reported that ^161^Tb delivers 2- to 6-fold higher absorbed doses to cell membranes than ^177^Lu, with the highest ratio (∼6.1-fold) observed precisely for the cell-surface localization. In a Geant4-DNA and MIRDcell study of emerging Auger-electron emitters, Fourie and co-workers (2026) [63] further demonstrated that the membrane absorbed dose increased 9-fold for ^177^Lu, 17-fold for ^161^Tb, and 30-fold for ^103^Pd when switching from cytoplasmic to cell-surface localization. In our calculations using a two-dimensional cell population, the increase in membrane S-value was calculated to be 9-fold for ^177^Lu, 13-fold for ^161^Tb, 3-fold for ^90^Y, 19-fold for ^166^Ho and 3-fold for both ^225^Ac and ^212^Pb when switching from cytoplasmic to cell-surface source localization. In the same study, ^161^Tb and ^103^Pd yielded membrane absorbed doses ∼10-fold higher than ^177^Lu for cell-surface localization. These differences are larger than the 6-fold difference observed in the present study, which reflect differences in the modeled cellular geometries and spatial arrangement of cells, including the closer cell configuration used by Fourie et al. compared with the more widely spaced two-dimensional cell population considered in this study. In all cases, the enhanced membrane dose from ^161^Tb is consistent with the substantial contribution of its short-range CE and AE, highly sensitive to source proximity to the membrane. Earlier dosimetric work by Champion et al. [64] already identified CE and AE as accounting for up to 88% of the dose deposited by ^161^Tb in cell-sized spheres, in agreement with the 83% obtained in this study. The biological relevance of increased membrane dose is further supported by the evidence that membrane irradiation by short-range electrons triggers ceramide-mediated apoptosis and impairs cell motility and invasion [62,65]. These findings highlight the impact of short-range AE and CE in determining local energy deposition, particularly when the radionuclide is located near the cell membrane.

Following cytoplasmic internalization, the relative importance of CE and AE increased substantially, particularly for ^161^Tb and ^166^Ho, whereas β-particles remained the dominant nucleus dose contributors for ^177^Lu (∼90%) and ^90^Y (100%), consistent with previously published analyses [30].

Compared with ^177^Lu, ^166^Ho resulted in lower nucleus and membrane S-values following cytoplasmic internalization despite its higher β-particle energy. The longer range of the β-particles emitted by ^166^Ho reduces local energy deposition within cellular dimensions, whereas the lower-energy β-particles emitted by ^177^Lu deposit a larger fraction of their energy close to the source. Under membrane-bound irradiation, however, ^166^Ho produced substantially higher membrane S-values due to the contribution of short-range AE and CE, while nucleus absorbed dose remained lower than for ^177^Lu. These findings suggest that ^166^Ho may represent an alternative therapeutic option when higher administered activities can be achieved.

Cross-dose contributions from neighboring cells were small but non-negligible, particularly for high-energy β-emitters. The highest nucleus cross-dose fractions were observed for ^90^Y, reaching approximately 9% and 6% for membrane-bound and cytoplasmic source localizations, respectively, whereas ^161^Tb showed the lowest contributions. These differences are consistent with the longer range of the β-particles emitted by ^90^Y, which allows energy deposition beyond the source cell, while the shorter-range emissions of ^161^Tb contribute predominantly to local irradiation. The relatively low cross-dose fractions agree with previous findings from cellular dosimetry studies [19,20].

Comparison with MIRDcell revealed differences between the two dosimetric approaches. For single cells, Geant4-derived S-values differed by 10–13% for membrane-bound ^177^Lu and 3–6% for ^90^Y. These discrepancies reflect differences in electron transport modelling, as Geant4 explicitly simulates particle interactions, whereas MIRDcell employs semi-analytical absorbed-fraction calculations based on the continuous-slowing-down approximation (CSDA) [66]. Similarly, Incerti et al. (2018) [67] reported deviations of up to 30% between Geant4-DNA and reference MIRD S-values for low-energy electrons. Differences in material assumptions, including the explicit lipid membrane in Geant4, may also contribute. Larger deviations of 25–32% were observed in two-dimensional colonies, particularly for membrane-bound activity. Unlike MIRDcell’s idealised cell arrangement, the Geant4 model incorporated a Gaussian spatial distribution, with randomly displaced nuclei, and a polystyrene substrate, affecting source-to-target distances and, as a result, the average energy deposition to the nucleus. Differences between colony self-dose and isolated-cell S-values further suggest an influence of geometric heterogeneity, induced by the random nucleus positions.

Nevertheless, the relatively limited cross-dose observed in the present two-dimensional cell population should not be directly extrapolated to three-dimensional tumors, where cells receive irradiation from multiple surrounding directions. This distinction is particularly relevant for β-emitters, whose particle ranges allow substantial cross-fire irradiation in densely packed tissues. França Velo and co-workers [68] demonstrated that cross-fire contributed approximately 96%, 86%, and 52% of the total absorbed dose from ^177^Lu in three-dimensional tumor clusters with intercellular spacings of 0, 10, and 30 μm, respectively. These contributions were substantially higher than the approximately 5% observed in the present 2D model, highlighting the strong dependence of cross-dose on cellular organization and spatial source distribution. Consequently, extending the present dosimetric framework to three-dimensional tumor models would allow a more representative assessment of cross-fire effects and heterogeneous activity distributions at larger spatial scales.

Collectively, these observations support the ongoing transition from simplified homogeneous dosimetry towards biologically realistic models. Previous studies have shown that heterogeneous dose distributions improve the interpretation of dose–effect relationships for ^177^Lu and ^161^Tb [69], and that explicit multicellular dosimetry frameworks substantially alter predicted survival relative to traditional single-cell approaches [20]. The present study complements these developments by demonstrating that the geometric assumptions used to calculate cellular S-values introduce uncertainties comparable to or exceeding those arising from radionuclide selection itself. Meaningful comparisons between published cellular dosimetry studies therefore require careful reporting of the geometric model, cell morphology, nucleus-to-cell volume ratio, and radionuclide localization assumptions. For example, cancer cells often exhibit larger nuclei than normal cells, with reported nucleus-to-cell radius ratios ranging from approximately 0.6 to 0.7 [70]. Additionally, it should be acknowledged that the exact distribution for the adherent cells on the well bottom is also cell line dependent.

Several limitations should be acknowledged. The simulated geometries represent idealized cellular morphologies and assume homogeneous activity distributions within each source compartment. Biological processes such as heterogeneous receptor expression, variable internalization kinetics, and non-uniform cell packing were not considered.

These limitations also identify important directions for future work. A logical next step would be the integration of experimentally derived activity distributions into multicellular Monte Carlo models, allowing the geometric assumptions investigated here to be evaluated in specific in vitro systems. Such an extention would further improve the simulations’ biological realism. Importantly, combining these dosimetric models with experimentally measured radiobiological endpoints will be necessary to determine how differences in cellular geometry and microscopic dose distributions translate into differences in biological response.

## Conclusion

This work presents a Monte Carlo framework for cellular S-value calculations in two-dimensional in vitro radiopharmaceutical dosimetry using Geant4 and MCNP6.2.

The results demonstrate that source localization, radionuclide spectra, and, most importantly, geometric model selection influence S-value calculations at the cellular and subcellular levels. Variations arising from cell morphology and spatial cell organization exceeded those corresponding to differences between radionuclides or interaction cross sections in Monte Carlo codes.

Among the investigated geometries, the ellipsoidal cell model provides a practical and realistic representation of adherent cells and is therefore recommended over the commonly used spherical approximation for in vitro dosimetry applications. More broadly, these findings emphasize that accurate reporting and selection of geometric assumptions are essential for meaningful comparison among cellular dosimetry studies.

Adoption of this model, together with transparent reporting of geometric assumptions, will improve the comparability and reproducibility of preclinical dosimetric studies. These findings support the continued development of increasingly realistic, yet practical, dosimetric models for establishing meaningful dose-effect relationships in TRT.

## Abbreviations

TRT: Targeted radionuclide therapy
MIRD: Medical internal radiation dose
CSDA: Continuous slowing down approximation
CH: Condensed history
TS: Track structure
AE: Auger electrons
CE: internal conversion eletcrons
TLD: Thermoluminescent dosimeter
RD: Relative percentage difference
S15: spherical cell model with 15 μm cellular diameter
EADL: Evaluated atomic data library
EEDL: Evaluated electron data library
EPDL97: Evaluated photon data libraries
EPRDATA14: Electron, photon and atomic relaxation data
EPICS2014: Electron, photon interaction cross sections (version 2014).

## Declarations Acknowledgements

This work used the Dutch national e-infrastructure with the support of the SURF Cooperative using no. EINF-15865.

Stefanos Margis acknowledges the use of AI agents (ChatGPT5.5 and scite.ai) partly for grammar polishing and readability improvements. The author(s) reviewed and edited the content as needed to ensure reliability.

## Author contributions

SM was the principal author of the manuscript and developed the Geant4 simulation models. Results presented in the manuscript were generated and analyzed by SM. FN, SH and MK composed the senior supervision team of this work and were involved in conceptualization, funding acquisition, methodology, review and editing. MK performed the additional simulations using MCNP6.2 monte carlo code and provided the relevant data shown in the main text. GT and KC contributed in the supervision and methodology of the Geant4 monte carlo models, as well as review and editing of the manuscript. IB and DB contributed in the conceptualization of the simulation models, review and editing, and to the biological interpretation of their application to 2D cell culture assays.

## Data and code availability

All data generated or analysed during this study are included in this published article and its supplementary file.

## Concent for publication

All authors have agreed.

## Ethics statement

Not applicable.

## References

1. Sartor O, De Bono J, Chi KN, et al. Lutetium-177–PSMA-617 for Metastatic Castration-Resistant Prostate Cancer. N Engl J Med. 2021;385(12):1091–1103. doi:10.1056/NEJMoa2107322

2. Strosberg J, El-Haddad G, Wolin E, et al. Phase 3 Trial of^177^ Lu-Dotatate for Midgut Neuroendocrine Tumors. N Engl J Med. 2017;376(2):125–135. doi:10.1056/NEJMoa1607427

3. Strosberg JR, Caplin ME, Kunz PL, et al. 177Lu-Dotatate plus long-acting octreotide versus high-dose long-acting octreotide in patients with midgut neuroendocrine tumours (NETTER-1): final overall survival and long-term safety results from an open-label, randomised, controlled, phase 3 trial. The Lancet Oncology. 2021;22(12):1752–1763. doi:10.1016/S1470-2045(21)00572-6

4. Vilgrain V, Pereira H, Assenat E, et al. Efficacy and safety of selective internal radiotherapy with yttrium-90 resin microspheres compared with sorafenib in locally advanced and inoperable hepatocellular carcinoma (SARAH): an open-label randomised controlled phase 3 trial. The Lancet Oncology. 2017;18(12):1624–1636. doi:10.1016/S1470-2045(17)30683-6

5. Bolcaen J, Combrink N, Spoormans K, et al. Biodosimetry, can it find its way to the nuclear medicine clinic? Front Nucl Med. 2023;3:1209823. doi:10.3389/fnume.2023.1209823

6. Buteau JP, Kostos L, Jackson PA, et al. First-in-human results of terbium-161 [^161^Tb]Tb-PSMA-I&T dual beta–Auger radioligand therapy in patients with metastatic castration-resistant prostate cancer (VIOLET): a single-centre, single-arm, phase 1/2 study. Published online 2025.

7. De Nardo L, Santi S, Dalla Pietà A, et al. Comparison of the dosimetry and cell survival effect of 177Lu and 161Tb somatostatin analog radiopharmaceuticals in cancer cell clusters and micrometastases. EJNMMI Phys. 2024;11(1):94. doi:10.1186/s40658-024-00696-2

8. Klaassen NJM, Arntz MJ, Gil Arranja A, Roosen J, Nijsen JFW. The various therapeutic applications of the medical isotope holmium-166: a narrative review. EJNMMI radiopharm chem. 2019;4(1):19. doi:10.1186/s41181-019-0066-3

9. Müller C, Umbricht CA, Gracheva N, et al. Terbium-161 for PSMA-targeted radionuclide therapy of prostate cancer. Eur J Nucl Med Mol Imaging. 2019;46(9):1919–1930. doi:10.1007/s00259-019-04345-0

10. Spoormans K, Crabbé M, Struelens L, De Saint-Hubert M, Koole M. A Review on Tumor Control Probability (TCP) and Preclinical Dosimetry in Targeted Radionuclide Therapy (TRT). Pharmaceutics. 2022;14(10):2007. doi:10.3390/pharmaceutics14102007

11. Sgouros G, Hobbs RF. Dosimetry for Radiopharmaceutical Therapy. Seminars in Nuclear Medicine. 2014;44(3):172–178. doi:10.1053/j.semnuclmed.2014.03.007

12. Sgouros G, Bolch WE, Chiti A, et al. ICRU REPORT 96, Dosimetry-Guided Radiopharmaceutical Therapy. J ICRU. 2021;21(1):1–212. doi:10.1177/14736691211060117

13. Capala J, Graves SA, Scott A, et al. Dosimetry for Radiopharmaceutical Therapy: Current Practices and Commercial Resources. J Nucl Med. 2021;62(Supplement 3):3S–11S. doi:10.2967/jnumed.121.262749

14. Garin E, Tselikas L, Guiu B, et al. Personalised versus standard dosimetry approach of selective internal radiation therapy in patients with locally advanced hepatocellular carcinoma (DOSISPHERE-01): a randomised, multicentre, open-label phase 2 trial. The Lancet Gastroenterology & Hepatology. 2021;6(1):17–29. doi:10.1016/S2468-1253(20)30290-9

15. Garin E, Tselikas L, Guiu B, et al. Long-Term Overall Survival After Selective Internal Radiation Therapy for Locally Advanced Hepatocellular Carcinomas: Updated Analysis of DOSISPHERE-01 Trial. J Nucl Med. 2024;65(2):264–269. doi:10.2967/jnumed.123.266211

16. Hermann AL, Dieudonné A, Ronot M, et al. Relationship of Tumor Radiation–absorbed Dose to Survival and Response in Hepatocellular Carcinoma Treated with Transarterial Radioembolization with^90^ Y in the SARAH Study. Radiology. 2020;296(3):673–684. doi:10.1148/radiol.2020191606

17. Pouget JP, Lozza C, Deshayes E, Boudousq V, Navarro-Teulon I. Introduction to Radiobiology of Targeted Radionuclide Therapy. Front Med. 2015;2. doi:10.3389/fmed.2015.00012

18. Tamborino G, Perrot Y, De Saint-Hubert M, et al. Modeling early radiation DNA damage occurring during [^177^ Lu]Lu-DOTA-[Tyr^3^]octreotate radionuclide therapy. J Nucl Med. Published online September 9, 2021:jnumed.121.262610. doi:10.2967/jnumed.121.262610

19. Tamborino G, De Saint-Hubert M, Struelens L, et al. Cellular dosimetry of [177Lu]Lu-DOTA-[Tyr3]octreotate radionuclide therapy: the impact of modeling assumptions on the correlation with in vitro cytotoxicity. EJNMMI Phys. 2020;7(1):8. doi:10.1186/s40658-020-0276-5

20. Tamborino G, Engbers P, De Wolf TH, et al. Establishing In Vitro Dosimetric Models and Dose–Effect Relationships for^177^ Lu-DOTATATE in Neuroendocrine Tumors. J Nucl Med. 2025;66(8):1291–1298. doi:10.2967/jnumed.125.269470

21. Bolch WE, Eckerman KF, Sgouros G, Thomas SR. MIRD Pamphlet No. 21: A Generalized Schema for Radiopharmaceutical Dosimetry—Standardization of Nomenclature. J Nucl Med. 2009;50(3):477–484. doi:10.2967/jnumed.108.056036

22. Goddu SM, Howell RW, Bouchet LG, Bolch WE, Rao DV. MIRD Cellular S values. Published online 1997.

23. Sgouros G, Roeske JC, McDevitt MR, et al. MIRD Pamphlet No. 22 (Abridged): Radiobiology and Dosimetry of α-Particle Emitters for Targeted Radionuclide Therapy. J Nucl Med. 2010;51(2):311–328. doi:10.2967/jnumed.108.058651

24. Vaziri B, Wu H, Dhawan AP, Du P, Howell RW, In collaboration with the SNMMI MIRD Committee: MIRD Pamphlet No. 25: MIRDcell V2.0 Software Tool for Dosimetric Analysis of Biologic Response of Multicellular Populations. J Nucl Med. 2014;55(9):1557–1564. doi:10.2967/jnumed.113.131037

25. Pacilio M, Lanconelli N, Lo Meo S, et al. Differences among Monte Carlo codes in the calculations of voxel values for radionuclide targeted therapy and analysis of their impact on absorbed dose evaluations. Medical Physics. 2009;36(5):1543–1552. doi:10.1118/1.3103401

26. Marcatili S, Pichard A, Courteau A, et al. Realistic multi-cellular dosimetry for^177^ Lu-labelled antibodies: model and application. Phys Med Biol. 2016;61(19):6935–6952. doi:10.1088/0031-9155/61/19/6935

27. Spoormans K, Crabbé M, Struelens L, Koole M. Morphological versus spherical cellular geometry models: impact on dose-response of CA20948 cells to 177Lu- and 161Tb-labeled DOTA-TATE and DOTA-LM3. EJNMMI Phys. 2025;13(1):8. doi:10.1186/s40658-025-00823-7

28. Alcocer-Ávila ME, Ferreira A, Quinto MA, Morgat C, Hindié E, Champion C. Radiation doses from 161Tb and 177Lu in single tumour cells and micrometastases. EJNMMI Phys. 2020;7(1):33. doi:10.1186/s40658-020-00301-2

29. Ruigrok EAM, Tamborino G, De Blois E, et al. In vitro dose effect relationships of actinium-225- and lutetium-177-labeled PSMA-I&T. Eur J Nucl Med Mol Imaging. 2022;49(11):3627–3638. doi:10.1007/s00259-022-05821-w

30. Spoormans K, Struelens L, Vermeulen K, De Saint-Hubert M, Koole M, Crabbé M. The Emission of Internal Conversion Electrons Rather Than Auger Electrons Increased the Nucleus-Absorbed Dose for^161^ Tb Compared with^177^ Lu with a Higher Dose Response for [^161^ Tb]Tb-DOTA-LM3 Than for [^161^ Tb]Tb-DOTATATE. J Nucl Med. 2024;65(10):1619–1625. doi:10.2967/jnumed.124.267873

31. Bastiaannet R, Liatsou I, F Hobbs R, Sgouros G. Large-scale in vitro microdosimetry via live cell microscopy imaging: implications for radiosensitivity and RBE evaluations in alpha-emitter radiopharmaceutical therapy. J Transl Med. 2023;21(1):144. doi:10.1186/s12967-023-03991-1

32. Nettleton JS, Lawson RS. Cellular dosimetry of diagnostic radionuclides for spherical and ellipsoidal geometry. Phys Med Biol. 1996;41(9):1845–1854. doi:10.1088/0031-9155/41/9/018

33. Šefl M, Incerti S, Papamichael G, Emfietzoglou D. Calculation of cellular S-values using Geant4-DNA: The effect of cell geometry. Applied Radiation and Isotopes. 2015;104:113–123. doi:10.1016/j.apradiso.2015.06.027

34. Nešković ĐD, Vuković M, Keta O, et al. Comparative analysis of early DNA damage in three human cell models exposed to Lu-177 and Tb-161 radionuclides using Geant4-DNA simulation toolkit. Applied Radiation and Isotopes. Published online November 2026:113079. doi:10.1016/j.apradiso.2026.113079

35. Agostinelli S, Allison J, Amako K, et al. Geant4—a simulation toolkit. Nuclear Instruments and Methods in Physics Research Section A: Accelerators, Spectrometers, Detectors and Associated Equipment. 2003;506(3):250–303. doi:10.1016/S0168-9002(03)01368-8

36. Allison J, Amako K, Apostolakis J, et al. Geant4 developments and applications. IEEE Trans Nucl Sci. 2006;53(1):270–278. doi:10.1109/TNS.2006.869826

37. Allison J, Amako K, Apostolakis J, et al. Recent developments in Geant4. Nuclear Instruments and Methods in Physics Research Section A: Accelerators, Spectrometers, Detectors and Associated Equipment. 2016;835:186–225. doi:10.1016/j.nima.2016.06.125

38. Werner, et al. CJ. MCNP User’s Manual Code Version 6.2. LA-UR-17-29981. Published online 2017.

39. Perkins ST, Cullen DE, Chen MH, Rathkopf J, Scofield J, Hubbell JH. Tables and Graphs of Atomic Subshell and Relaxation Data Derived from the LLNL Evaluated Atomic Data Library (EADL), Z = 1--100. 1991:UCRL--50400-Vol.30, 10121422. doi:10.2172/10121422

40. Perkins ST, Cullen DE, Seltzer SM. Tables and Graphs of Electron-Interaction Cross Sections from 10 eV to 100 GeV Derived from the LLNL Evaluated Electron Data Library (EEDL), Z = 1-100. Report No UCRL-50400-V31. Published online November 12, 1991.

41. Cullen DE, Hubbell JH, Kissel L. “EPDL97: The evaluated photon data library, 97 Version.” Report No UCRL-LR-50400-V6-R5. Published online 1997.

42. Cullen DE. EPICS2014: Electron Photon Interaction Cross Sections. NUCLEAR DATA SECTION. 2015;IAEA-NDS218. https://www-nds.iaea.org/epics2014/.

43. Lillhök J, Billnert-Maróti R, Anastasiadis A. MCNP 6.2 simulations of energy deposition in low-density volumes corresponding to unit-density volumes on the nanometre level. Radiation Measurements. 2022;157:106831. doi:10.1016/j.radmeas.2022.106831

44. Kyriakou I, Ivanchenko V, Sakata D, et al. Influence of track structure and condensed history physics models of Geant4 to nanoscale electron transport in liquid water. Physica Medica. 2019;58:149–154. doi:10.1016/j.ejmp.2019.01.001

45. Kyriakou I, Sakata D, Tran HN, et al. Review of the Geant4-DNA Simulation Toolkit for Radiobiological Applications at the Cellular and DNA Level. Cancers. 2021;14(1):35. doi:10.3390/cancers14010035

46. Sakata D, Incerti S, Bordage MC, et al. An implementation of discrete electron transport models for gold in the Geant4 simulation toolkit. Journal of Applied Physics. 2016;120(24):244901. doi:10.1063/1.4972191

47. Sakata D, Kyriakou I, Tran HN, et al. Electron track structure simulations in a gold nanoparticle using Geant4-DNA. Physica Medica. 2019;63:98–104. doi:10.1016/j.ejmp.2019.05.023

48. Zein SA, Bordage MC, Tran HN, et al. Monte Carlo simulations of electron interactions with the DNA molecule: A complete set of physics models for Geant4-DNA simulation toolkit. Nuclear Instruments and Methods in Physics Research Section B: Beam Interactions with Materials and Atoms. 2023;542:51–60. doi:10.1016/j.nimb.2023.06.004

49. Nicolanti F, Caccia B, Cartoni A, et al. Geant4-DNA development for atmospheric applications: N 2, O 2 and CO 2 models implementation. Physica Medica. 2024;128:104838. doi:10.1016/j.ejmp.2024.104838

50. Kyriakou I, Emfietzoglou D, Ivanchenko V, et al. Microdosimetry of electrons in liquid water using the low-energy models of Geant4. Journal of Applied Physics. 2017;122(2):024303. doi:10.1063/1.4992076

51. Lazarakis P, Incerti S, Ivanchenko V, et al. Investigation of track structure and condensed history physics models for applications in radiation dosimetry on a micro and nano scale in Geant4. Biomed Phys Eng Express. 2018;4(2):024001. doi:10.1088/2057-1976/aaa6aa

52. Levrague V, Alcocer-Ávila M, Otmani SL, et al. Impact of intracellular radionuclide distribution in a Monte Carlo biophysical 3D multi-cellular model for targeted alpha therapy. Medical Physics. 2025;52(7):e17917. doi:10.1002/mp.17917

53. Werner C, Bull J, Solomon C, et al. MCNP Version 6.2 Release Notes. 2018:LA-UR--18-20808, 1419730. doi:10.2172/1419730

54. Freudenberg R, Wendisch M, Kotzerke J. Geant4-Simulations for cellular dosimetry in nuclear medicine. Zeitschrift für Medizinische Physik. 2011;21(4):281–289. doi:10.1016/j.zemedi.2011.08.003

55. ICRU Report No. 46, ed. Photon, Electron, Proton, and Neutron Interaction Data for Body Tissues. International Commission on Radiation Units and Measurements; 1992.

56. Balaban NQ, Schwarz US, Riveline D, et al. Force and focal adhesion assembly: a close relationship studied using elastic micropatterned substrates. Nat Cell Biol. 2001;3(5):466–472. doi:10.1038/35074532

57. Kanchanawong P, Shtengel G, Pasapera AM, et al. Nanoscale architecture of integrin-based cell adhesions. Nature. 2010;468(7323):580–584. doi:10.1038/nature09621

58. Chatzipapas KP, Papachristou K, Visvikis D, Incerti S, Hazle JD, Kagadis GC. In silico assessment of cellular damage from Lu-177, Ac-225, and Pb-212 therapeutic radionuclides. Medical Physics. 2025;52(11):e70089. doi:10.1002/mp.70089

59. ICRP. Nuclear Decay Data for Dosimetric Calculations. Ann ICRP. 2008;38(3):9–10. doi:10.1016/j.icrp.2008.10.004

60. Arce P, Archer JW, Arsini L, et al. Results of a Geant4 benchmarking study for bio-medical applications, performed with the G4-Med system. Medical Physics. 2025;52(5):2707–2761. doi:10.1002/mp.17678

61. Kerr CP, Sheehan-Klenk J, Grudzinski JJ, et al. Effects of clinically relevant radionuclides on the activation of a type I interferon response by radiopharmaceuticals in syngeneic murine tumor models. Cancer Biology. Preprint posted online July 16, 2024. doi:10.1101/2024.07.10.602990

62. Larouze A, Alcocer-Ávila M, Morgat C, Champion C, Hindié E. Membrane and Nuclear Absorbed Doses from^177^ Lu and^161^ Tb in Tumor Clusters: Effect of Cellular Heterogeneity and Potential Benefit of Dual Targeting—A Monte Carlo Study. J Nucl Med. 2023;64(10):1619–1624. doi:10.2967/jnumed.123.265509

63. Fourie H, Bolcaen J, Peterson SW, Zeevaart JR. Absorbed doses to single cells from radionuclides Tb-161, Pd-103, Pd-109, and Er-165 in different cellular compartments and neighbour cells. Phys Med Biol. 2026;71(1):01NT01. doi:10.1088/1361-6560/ae2b48

64. Champion C, Quinto MA, Morgat C, Zanotti-Fregonara P, Hindié E. Comparison between Three Promising ß-emitting Radionuclides,^67^ Cu,^47^ Sc and^161^ Tb, with Emphasis on Doses Delivered to Minimal Residual Disease. Theranostics. 2016;6(10):1611–1618. doi:10.7150/thno.15132

65. Paillas S, Ladjohounlou R, Lozza C, et al. Localized Irradiation of Cell Membrane by Auger Electrons Is Cytotoxic Through Oxidative Stress-Mediated Nontargeted Effects. Antioxidants & Redox Signaling. 2016;25(8):467–484. doi:10.1089/ars.2015.6309

66. Katugampola S, Wang J, Rosen A, Howell RW. MIRD Pamphlet No. 27: MIRDcell V3, a Revised Software Tool for Multicellular Dosimetry and Bioeffect Modeling. J Nucl Med. 2022;63(9):1441–1449. doi:10.2967/jnumed.121.263253

67. Incerti S, Kyriakou I, Bernal MA, et al. Geant4-DNA example applications for track structure simulations in liquid water: A report from the Geant4-DNA Project. Medical Physics. 2018;45(8). doi:10.1002/mp.13048

68. Velo AF, O’Donoghue J, Carter L, Lerner E, Bodei L, Humm JL. Multiscale Monte Carlo-based dosimetry of 177Lu and 211At across distinct tumor microarchitectures. EJNMMI Phys. Published online October 25, 2026. doi:10.1186/s40658-026-00961-6

69. Spoormans K, Struelens L, Koole M, Crabbé M. From uniform to heterogeneous dose models: connecting cellular and tumor absorbed dose-response for [177Lu]Lu-DOTATATE and [161Tb]Tb-DOTATATE. Eur J Nucl Med Mol Imaging. 2026;53(6):3809–3816. doi:10.1007/s00259-026-07770-0

70. Moore MJ, Sebastian JA, Kolios MC. Determination of cell nucleus-to-cytoplasmic ratio using imaging flow cytometry and a combined ultrasound and photoacoustic technique: a comparison study. J Biomed Opt. 2019;24(10):1–10. doi:10.1117/1.JBO.24.10.106502

