## Supplementary Information for "A Monte Carlo Framework for Cellular S-value Calculations in 2D In Vitro Radiopharmaceutical Dosimetry Across Therapeutic Radionuclides"

### Supplementary Material

**Table S1.** Impact of cell size and geometry on S (Nucleus←Medium) $\left(\frac{Gy}{Bq \cdot s}\right)$ under uniform medium irradiation. All calculations are based on the complete ICRP107 emission spectra [58].

| Radionuclide | Cell geometry | 10 μm | 15 μm | 20 μm | |
|---|---|---|---|---|---|
| | Sphere | 1.29E-10 | 1.29E-10 | 1.29E-10 | - |
| $^{177}$**Lu** | Ellipsoid | 1.19E-10 | 1.17E-10 | 1.14E-10 | 10% |
| | Cone | 1.23E-10 | 1.17E-10 | 1.13E-10 | 9% |
| | Sphere | 1.81E-10 | 1.67E-10 | 1.66E-10 | - |
| $^{161}$**Tb** | Ellipsoid | 1.58E-10 | 1.48E-10 | 1.43E-10 | 13% |
| | Cone | 1.48E-10 | 1.48E-10 | 1.44E-10 | 14% |
| | Sphere | 5.21E-10 | 5.24E-10 | 5.21E-10 | - |
| $^{90}$**Y** | Ellipsoid | 4.88E-10 | 4.77E-10 | 4.73E-10 | 8% |
| | Cone | 4.89E-10 | 4.83E-10 | 4.75E-10 | 8% |
| | Sphere | 4.94E-10 | 4.88E-10 | 4.85E-10 | - |
| $^{166}$**Ho** | Ellipsoid | 4.40E-10 | 4.46E-10 | 4.39E-10 | 10% |
| | Cone | 4.58E-10 | 4.33E-10 | 4.39E-10 | 9% |
| | Sphere | 7.54E-09 | 7.72E-09 | 7.83E-09 | - |
| $^{212}$**Pb** | Ellipsoid | 7.05E-09 | 6.91E-09 | 6.69E-09 | 11% |
| | Cone | 6.98E-09 | 6.93E-09 | 6.64E-09 | 11% |
| | Sphere | 2.55E-08 | 2.68E-08 | 2.68E-08 | - |
| $^{225}$**Ac** | Ellipsoid | 2.41E-08 | 2.31E-08 | 2.25E-08 | 12% |
| | Cone | 2.33E-08 | 2.27E-08 | 2.25E-08 | 13% |

$< \mathrm{RD} >$ is the average relative difference calculated from $\frac{|\mathrm{D}_{\mathrm{ellipsoid/cone}} - \mathrm{D}_{\mathrm{sphere}}|}{\mathrm{D}_{\mathrm{sphere}}} \times 100\%$

#### Examples of distribution S (Whole Cell←Medium) () per whole cell with $^{177}Lu$:

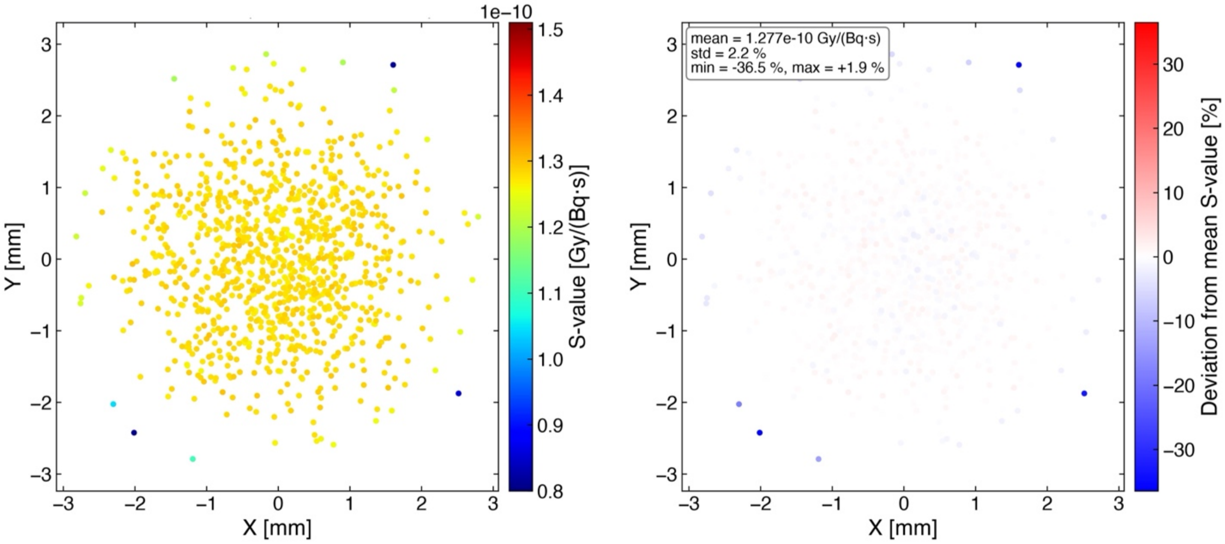


**Fig S1.** Example of per whole cell distribution S (whole cell←Medium) (Gy/Bq·s) with $^{177}Lu$ for $10^{12}$ events.

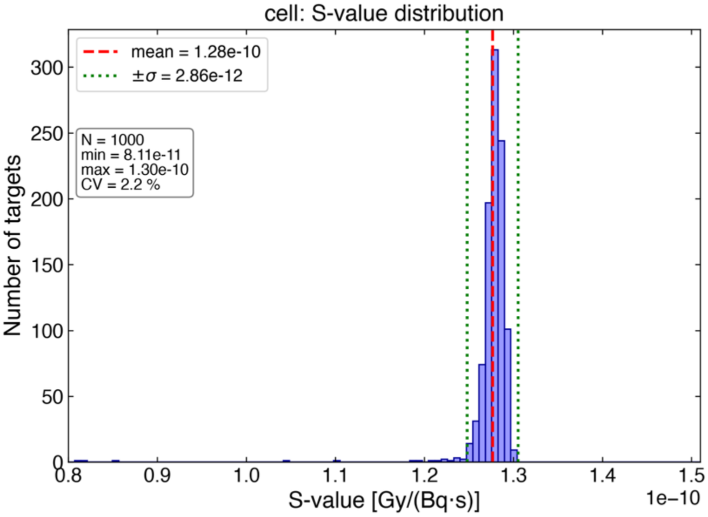


**Fig S2.** Distribution of per whole cell S-values shown in Fig S1. The log-normal distribution confirms that uniform medium irradiation does not result in uniform absorbed dose among cells of the colony due to the stochastic nature of energy deposition.

#### Examples of distribution S (Nucleus←Medium) (Gy/Bq·s) per nuclei:

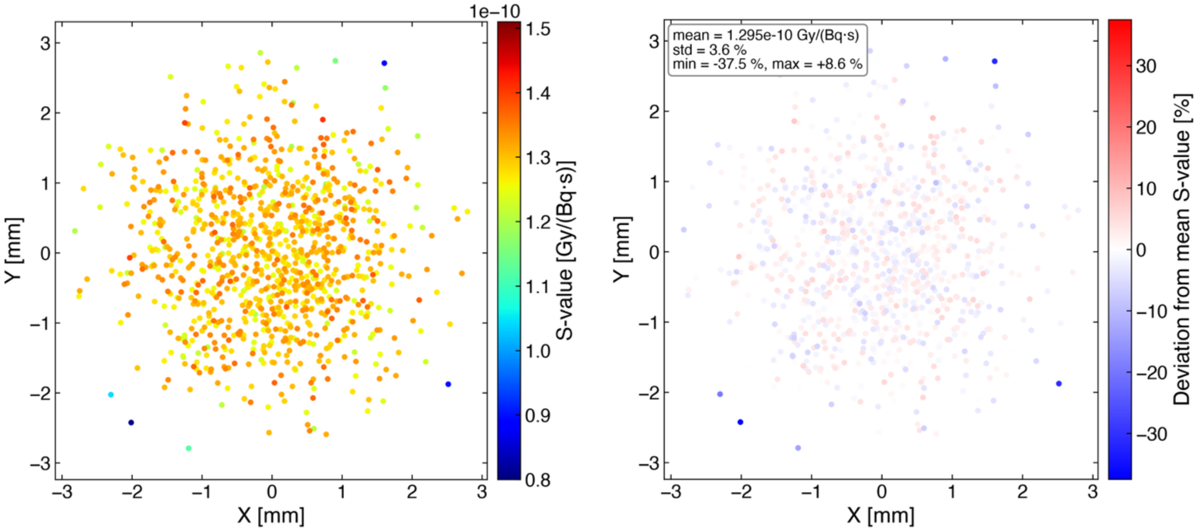


**Fig S3.** Example of per nucleus distribution S (Nucleus←Medium) (Gy/Bq·s) with $^{177}Lu$ for $10^{12}$ events.

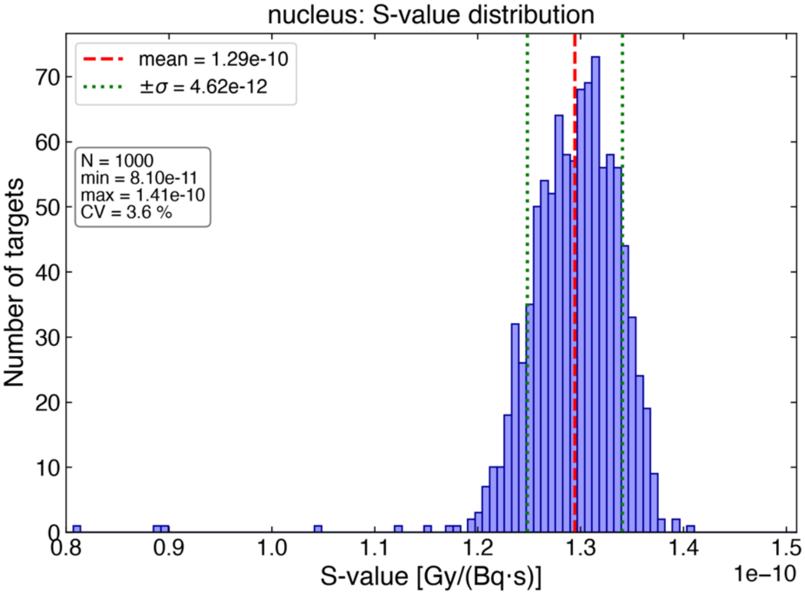


**Fig S4.** Distribution of per nucleus S-values shown in Fig.S3. The log-normal distribution confirms that uniform medium irradiation does not result in uniform absorbed dose among cells of the colony due to the stochastic nature of energy deposition.

#### Examples of distribution S (Cell Membrane←Medium) (Gy/Bq·s) per membrane:

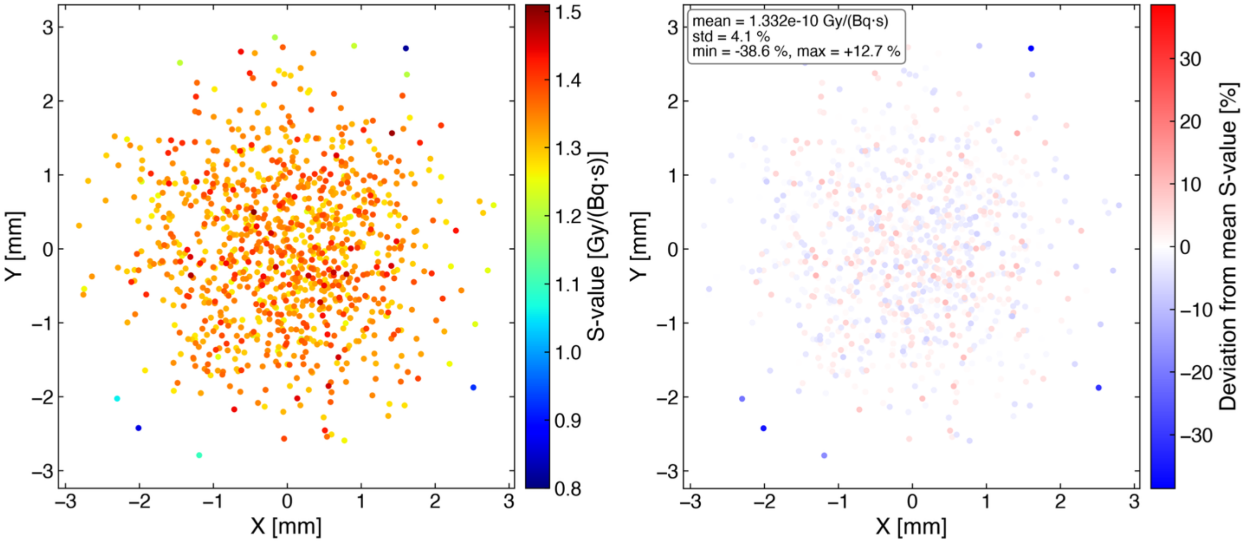


**Fig S5.** Example of per membrane distribution S (Cell Membrane←Medium) (Gy/Bq·s) with $^{177}Lu$ for $10^{12}$ evernts.

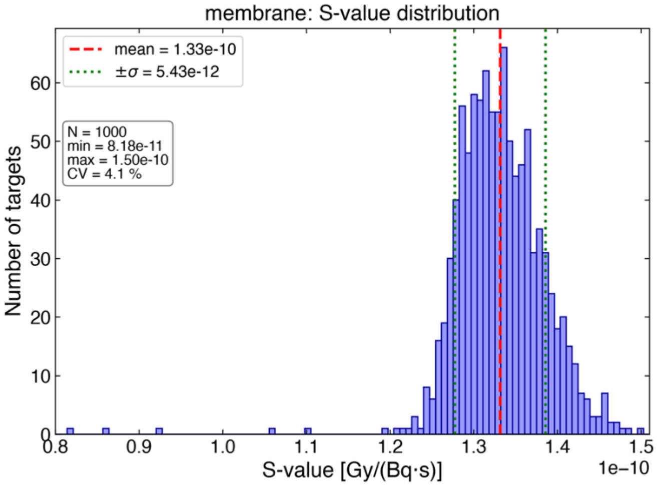


**Fig S6.** Distribution of per membrane S-values shown in Fig S5. The log-normal distribution confirms that uniform medium irradiation does not result in uniform absorbed dose among cells of the colony due to the stochastic nature of energy deposition.

#### S-value (Gy/Bq·s) comparison: MIRDcell vs Geant4

**Table S2. Single-cell self-dose comparison: MIRDcell vs Geant4.** Comparison of self S(N←CM) and S(N←Cyto) between Geant4 (G4EmLivermore) and MIRDcell. $^{177}Lu$ and $^{90}Y$ were selected as reference to cover both short- and long-range beta emitters. In both cases a spherical nucleus was placed in the center of the cell and was the main target of interest.

| Cell / Nucleus (μm) | Radionuclide | S(N←CM) MIRDcell | S(N←CM) Geant4 | RD (%) | S(N←Cyto) MIRDcell | S(N←Cyto) Geant4 | RD (%) |
| --- | --- | --- | --- | --- | --- | --- | --- |
| 10 / 6 | $^{177}Lu$ | 3.32E−04 | 3.69E−04 | +11 | 6.39E−04 | 6.75E−04 | +6 |
| | $^{90}Y$ | 1.16E−04 | 1.10E−04 | −5 | 1.95E−04 | 1.83E−04 | −6 |
| 14 / 8 | $^{177}Lu$ | 1.61E−04 | 1.81E−04 | +12 | 3.07E−04 | 3.37E−04 | +10 |
| | $^{90}Y$ | 5.83E−05 | 5.55E−05 | −5 | 1.01E−04 | 9.61E−05 | −5 |
| 20 / 12 | $^{177}Lu$ | 7.70E−05 | 8.72E−05 | +13 | 1.38E−04 | 1.52E−04 | +10 |
| | $^{90}Y$ | 2.86E−05 | 2.78E−05 | −3 | 4.82E−05 | 4.63E−05 | −4 |

RD (%) = (Geant4 − MIRDcell)/MIRDcell × 100%

**Table S3. 2D colony self-dose comparison: MIRDcell vs Geant4**. Comparison of self S(N←CM) and self S(N←Cyto) between Geant4 (G4EmLivermore) and MIRDcell. $^{177}Lu$ and $^{90}Y$ as reference comparison to cover both short- and long-range beta emitters. Geant4 geometry is composed out of 1,000 cells positioned following a Gaussian distribution along the well plate; each spherical cell includes a spherical nucleus in random positions to increase biological realism. MIRDcell uses perfectly centered spherical nuclei along 973 cells placed on a fixed grid with 180 μm average distance between cells.

| Cell / Nucleus (μm) | Radionuclide | S(N←CM) MIRDcell | S(N←CM) Geant4 | RD (%) | S(N←Cyto) MIRDcell | S(N←Cyto) Geant4 | RD (%) |
| --- | --- | --- | --- | --- | --- | --- | --- |
| 10 / 6 | $^{177}Lu$ | 3.32E−04 | 4.07E−04 | +23 | 6.40E−04 | 6.30E−04 | −2 |
| | $^{90}Y$ | 1.16E−04 | 1.30E−04 | +12 | 1.95E−04 | 1.88E−04 | −3 |
| 14 / 8 | $^{177}Lu$ | 1.62E−04 | 1.99E−04 | +23 | 3.08E−04 | 3.09E−04 | 0 |
| | $^{90}Y$ | 5.84E−05 | 6.58E−05 | +13 | 1.01E−04 | 9.74E−05 | −4 |
| 20 / 12 | $^{177}Lu$ | 7.71E−05 | 9.49E−05 | +23 | 1.38E−04 | 1.42E−04 | +3 |
| | $^{90}Y$ | 2.87E−05 | 3.22E−05 | +12 | 4.82E−05 | 4.66E−05 | −3 |

RD (%) = (Geant4 − MIRDcell)/MIRDcell × 100%

**Table S4. 2D colony cross-dose comparison: MIRDcell vs Geant4**. Comparison of cross S(N←CM) and cross S(N←Cyto) between Geant4 (G4EmLivermore) and MIRDcell. $^{177}Lu$ and $^{90}Y$ as reference comparison to cover both short- and long-range beta emitters. Geant4 geometry is composed out of 1,000 cells positioned following a Gaussian distribution along the well plate; each spherical cell includes a spherical nucleus in random positions to increase biological realism. MIRDcell uses perfectly centered spherical nuclei along 973 cells placed on a fixed grid with 180 μm average distance between cells.

| Cell / Nucleus (μm) | Radionuclide | S(N←CM) MIRDcell | S(N←CM) Geant4 | RD (%) | S(N←Cyto) MIRDcell | S(N←Cyto) Geant4 | RD (%) |
|---|---|---|---|---|---|---|---|
| 10 / 6 | $^{177}Lu$ | 6.76E−07 | 9.55E−06 | 1313 | 6.72E−07 | 9.43E−06 | 1303 |
| | $^{90}Y$ | 1.21E−06 | 6.31E−06 | 421 | 1.21E−06 | 6.31E−06 | 421 |
| 14 / 8 | $^{177}Lu$ | 6.81E−07 | 9.04E−06 | 1228 | 6.78E−07 | 8.89E−06 | 1212 |
| | $^{90}Y$ | 1.21E−06 | 6.23E−06 | 415 | 1.21E−06 | 6.18E−06 | 411 |
| 20 / 12 | $^{177}Lu$ | 6.94E−07 | 7.57E−06 | 990 | 6.87E−07 | 7.49E−06 | 991 |
| | $^{90}Y$ | 1.21E−06 | 5.67E−06 | 369 | 1.21E−06 | 5.64E−06 | 366 |

RD (%) = (Geant4 − MIRDcell)/MIRDcell × 100%

**Table S5. 2D colony total-dose comparison: MIRDcell vs Geant4**. Comparison of total S(N←CM) and total S(N←Cyto) between Geant4 (G4EmLivermore) and MIRDcell. $^{177}Lu$ and $^{90}Y$ as reference comparison to cover both short- and long-range beta emitters. Geant4 geometry is composed out of 1,000 cells positioned following a Gaussian distribution along the well plate; each spherical cell includes a spherical nucleus in random positions to increase biological realism. MIRDcell uses perfectly centered spherical nuclei along 973 cells placed on a fixed grid with 180 μm average distance between cells.

| Cell / Nucleus (μm) | Radionuclide | S(N←CM) MIRDcell | S(N←CM) Geant4 | RD (%) | S(N←Cyto) MIRDcell | S(N←Cyto) Geant4 | RD (%) |
|---|---|---|---|---|---|---|---|
| 10 / 6 | $^{177}Lu$ | 3.33E−04 | 4.16E−04 | +25 | 6.40E−04 | 6.40E−04 | 0 |
| | $^{90}Y$ | 1.17E−04 | 1.36E−04 | +16 | 1.96E−04 | 1.95E−04 | −1 |
| 14 / 8 | $^{177}Lu$ | 1.62E−04 | 2.08E−04 | +28 | 3.08E−04 | 3.18E−04 | +3 |
| | $^{90}Y$ | 5.96E−05 | 7.20E−05 | +21 | 1.02E−04 | 1.04E−04 | +2 |
| 20 / 12 | $^{177}Lu$ | 7.78E−05 | 1.02E−04 | +32 | 1.39E−04 | 1.49E−04 | +7 |
| | $^{90}Y$ | 2.99E−05 | 3.79E−05 | +27 | 4.94E−05 | 5.22E−05 | +6 |

RD (%) = (Geant4 − MIRDcell)/MIRDcell × 100%
